# Metabolism-disrupting chemicals alter myogenic differentiation and insulin signaling in C2C12 cells

**DOI:** 10.64898/2026.12.04.770465

**Authors:** Reinaldo S. dos Santos, Ana Maria Sempere Bonete, Julie Massart, Daniel Guzman-Llorens, Juliette Legler, Bernard Fromenty, Laura Marroqui, Jorke Kamstra, Angel Nadal

## Abstract

Skeletal muscle plays a central role in whole-body glucose disposal, and perturbations in muscle homeostasis have been linked to insulin resistance and type 2 diabetes. Metabolism-disrupting chemicals (MDCs) are environmental contaminants that interfere with metabolic regulation, yet their effects on skeletal muscle remain insufficiently characterized. Here, we evaluated six representative MDCs, namely perfluorooctanoic acid (PFOA), bisphenol A (BPA), triclosan (TCS), dichlorodiphenyldichloroethylene (DDE), triphenyl phosphate (TPP), and tributyltin (TBT), using the murine C2C12 skeletal muscle model. Cells were exposed to two concentrations of MDCs (1 nM and 1 uM) either after differentiation or throughout the differentiation process. In differentiated myotubes, MDCs produced limited effects on insulin-responsive signaling, mitochondrial respiration, and reactive oxygen species (ROS) production, with only 1 μM TPP significantly increasing intracellular ROS levels. In contrast, exposure during differentiation consistently impaired myogenic differentiation, reducing myosin heavy chain expression by 60-90% across all compounds. Under these conditions, PFOA, BPA, TCS, and TPP at 1 nM, as well as TBT at 100 nM, also altered AKT phosphorylation, whereas mitochondrial respiration and ROS production remained unaffected. Transcriptomic profiling of cells exposed throughout the differentiation process revealed marked heterogeneity among compounds, with TCS producing the strongest and PFOA the weakest transcriptional response. Notably, the magnitude of transcriptional perturbation was not proportional to the impairment of myogenic differentiation, indicating that similar phenotypic outcomes may arise through distinct molecular mechanisms. Altogether, these findings suggest that myogenic differentiation is particularly susceptible to chemical disruption and support the potential use of the C2C12 differentiation model as an initial screening assay to identify and prioritize chemicals that interfere with myogenic differentiation.

**Highlights:**

- MDCs consistently impaired myogenic differentiation in C2C12 cells.
- Insulin signaling and mitochondrial endpoints showed limited effects.
- TCS induced the strongest transcriptomic response among tested MDCs.
- Phenotypic and transcriptomic data revealed distinct MDC responses.
- C2C12 differentiation is a sensitive platform for MDC screening.

## 1. Introduction

Type 2 diabetes (T2D) has become a major global public-health challenge, with estimates indicating that approximately 590 million adults live with diabetes (Genitsaridi et al., 2026). This disease is characterized by defective insulin action in key insulin-sensitive tissues, including skeletal muscle, adipose tissue, and the liver, together with progressive loss of functional β-cell mass (Lu et al., 2024). Because skeletal muscle is the principal site of insulin-stimulated glucose disposal, impaired insulin responsiveness in this tissue is an early and critical contributor to systemic insulin resistance and T2D development (DeFronzo and Tripathy, 2009).

There is growing evidence that exposure to endocrine-disrupting chemicals (EDCs) is an environmental factor contributing to metabolic dysfunction and the onset of T2D (Heindel et al., 2017; Martínez-Pinna et al., 2023; Mimoto et al., 2017). A specific subgroup of EDCs, termed metabolism-disrupting chemicals (MDCs), is characterized by its capacity to interfere with metabolic homeostasis, through endocrine-related mechanisms, thereby increasing susceptibility to disorders such as obesity, T2D, and metabolic dysfunction-associated steatotic liver disease (Heindel et al., 2017; La Merrill et al., 2025; Nadal et al., 2026, 2017). Despite multiple experimental and epidemiological studies linking MDCs to metabolic dysfunction, the lack of validated and standardized testing strategies limits the systematic identification and characterization of chemicals with metabolism-disrupting potential (Legler et al., 2020). To address this gap, the GOLIATH project, launched by the European Commission within the Horizon 2020 programme, aimed to develop and harmonize experimental protocols for detecting MDC-induced metabolic toxicity via endocrine-relevant mechanisms (Legler et al., 2020).

Skeletal muscle represents a particularly relevant target tissue for MDC assessment, not only because of its major role in whole-body glucose uptake, but also due to its sensitivity to disruptions in insulin signaling, oxidative stress regulation, and bioenergetic homeostasis (Merz and Thurmond, 2020). Perturbation in these processes can compromise muscle metabolic flexibility and contribute to the early stages of insulin resistance preceding T2D development.

In the present study, we used the murine myoblast cell line C2C12, a well-established system for studying myogenic differentiation and metabolic regulation (Abdelmoez et al., 2020; Wong et al., 2020), to investigate metabolism-disrupting activity in skeletal muscle cells. Cells were exposed to six representative MDCs, namely perfluorooctanoic acid (PFOA), bisphenol A (BPA), triclosan (TCS), dichlorodiphenyldichloroethylene (DDE), triphenyl phosphate (TPP), and tributyltin (TBT). These chemicals were selected to represent a range of mechanisms relevant to metabolic disruption, such as interference with insulin signaling, nuclear receptor activation, mitochondrial function, and oxidative stress regulation (La Merrill et al., 2025; Legler et al., 2020; Marroqui et al., 2018; Nadal et al., 2017). Exposure concentrations were chosen based on levels reported in human biomonitoring studies for each compound (Dodson et al., 2014; Göckener et al., 2020; Henríquez-Hernández et al., 2021; Kannan et al., 1999; Tschersich et al., 2021; Vandenberg et al., 2010).

Previous studies have shown that exposure to BPA impairs myogenic differentiation and insulin responsiveness in muscle cells (Batista et al., 2012; Go et al., 2018; Ke et al., 2025; Tipbunjong et al., 2024). However, evidence regarding the impact of the other five chemicals on skeletal muscle remains limited, highlighting the need for studies examining multiple MDCs in a standardized muscle model. Therefore, to investigate the effects of the selected chemicals on skeletal muscle, we established two complementary *in vitro* exposure paradigms in C2C12 myotubes, designed to capture: 1) acute effects in differentiated cells and 2) differentiation-associated effects of repeated exposure during myogenesis. Using these two approaches, we assessed alterations in insulin signaling, reactive oxygen species (ROS) production, mitochondrial function, and global gene expression to determine whether different MDCs disrupt skeletal muscle metabolic homeostasis.

## 2. Materials and Methods

### 2.1. Chemicals

Chemicals used herein were purchased as follows: PFOA (Cat. No. 77262), BPA (Cat. No. 239658), TCS (Cat. No. PHR1338), DDE (Cat. No. 123897), TPP (Cat. No. 241288), and TBT (Cat. No. T50202) were obtained from Sigma-Aldrich (Barcelona, Spain). All stock solutions were weekly prepared by dissolving in 100% cell-culture grade DMSO (Sigma-Aldrich; Cat No D2650) and stored at −20°C.

### 2.2. Culture and differentiation of C2C12 cells

The mouse myoblast cell line C2C12 (RRID: CVCL_0188, Cat No. CRL-1772, ATCC, Manassas, VA, USA) was cultured in Dulbecco’s Modified Eagle’s Medium (DMEM) containing 4 mM L-glutamine, 25 mM glucose, 1 mM sodium pyruvate, 17.86 mM sodium bicarbonate (Cat No 30-2002, ATCC). This medium was supplemented with 10% fetal bovine serum (FBS), and 100 U/mL penicillin, and 0.1 mg/mL streptomycin, and is hereafter referred to as growth medium (GM).

For differentiation into myotubes, C2C12 myoblasts were seeded and cultured in GM for 2 days. Once the cells reached 80-90% confluence, GM was replaced with differentiation medium consisting of DMEM (Cat No 30-2002, ATCC) supplemented with 2% horse serum and 1% penicillin/streptomycin. The differentiation medium was changed every 2 days. Both growing myoblasts and differentiated myotubes were kept at 37 °C in 95% humidified air and 5% CO_2_.

### 2.3. Exposure to test chemicals

Two experimental setups were used to expose C2C12 cells to the test chemicals (Fig. 1). In the first setup (Figure 1a), myoblasts were differentiated for five days in the absence of MDCs. On Day 5, the cells were treated with either vehicle (0.1% DMSO) or individual test chemicals prepared in differentiation medium. After 48 h of exposure (i.e., on Day 7), cells were either stimulated with insulin and harvested for Western blot analysis or used for ROS measurement (Fig. 1A).

**Figure 1.**
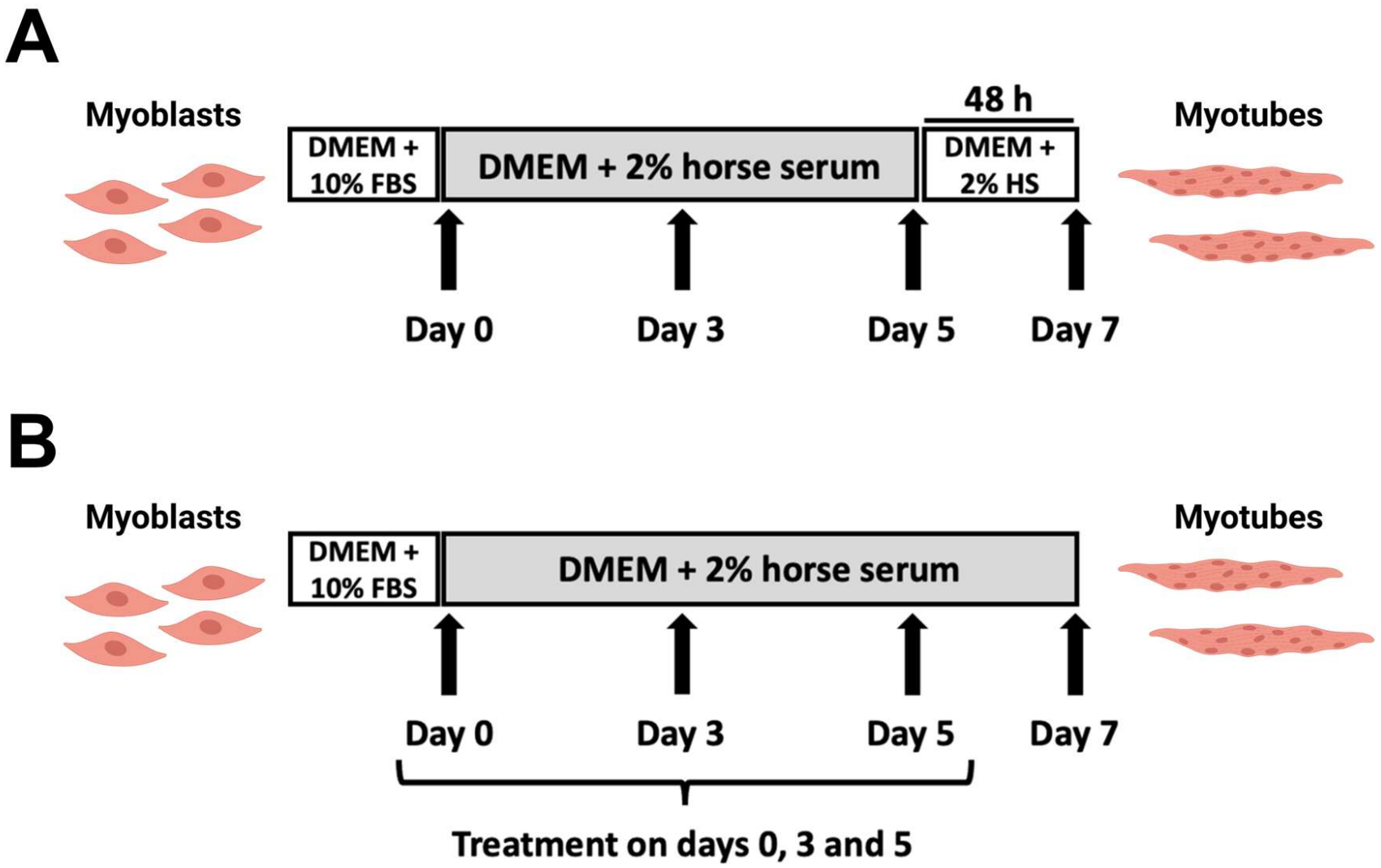
Experimental design for chemical exposure in C2C12 cells. (A) *Acute exposure setup*. C2C12 myoblasts were differentiated in DMEM supplemented with 2% horse serum (HS) for 5 days in the absence of MDCs. Differentiation medium was refreshed every 2-3 days (indicated by arrows). On Day 5, cells were exposed to either vehicle (0.1% DMSO) or individual test chemicals prepared in differentiation medium. On Day 7, cells were either stimulated with insulin and collected for Western blot analysis or used for ROS measurements. (B) *Repeated exposure setup*. C2C12 cells were exposed to either vehicle (0.1% DMSO) or individual test chemicals throughout the differentiation period (Day 0-7). Differentiation medium containing vehicle or test chemicals was refreshed every 2-3 days (indicated by arrows). On Day 7, cells were subjected to insulin stimulation, ROS measurement, mitochondrial function analysis, or mRNA-seq. Figure created with BioRender.com.

In the second setup (Figure 1b), cells were repeatedly exposed to either vehicle (0.1% DMSO) or individual MDCs prepared in differentiation medium throughout the differentiation period (Day 0 to Day 7). The differentiation medium containing vehicle or test chemicals was refreshed every 2-3 days. On Day 7, cells were subjected to the following analyses: insulin stimulation, ROS measurement, mitochondrial function analysis, and mRNA sequencing (mRNA-seq) (Fig. 1B).

### 2.4. ROS measurement

ROS generation was assessed using the fluorescent probe 2′,7′-dichlorofluorescein diacetate (DCF; Sigma-Aldrich, Barcelona, Spain) as described elsewhere (Dos Santos et al., 2022). After incubation for 30 minutes, DCF fluorescence was measured in a POLASTAR plate reader (BMG Labtech, Germany).

### 2.5. Cell response to insulin stimulation

On day 7 of differentiation, in both experimental setups, cells were incubated in starvation medium (DMEM supplemented with 4 mM L-glutamine, 25 mM glucose, 1 mM sodium pyruvate, 17.86 mM sodium bicarbonate, 100 U/mL penicillin, and 0.1 mg/mL streptomycin) for 4 h prior to insulin stimulation. At the end of this incubation, cells were stimulated with insulin (10 and 100 nM) for 15 minutes. After stimulation, cells were placed onto ice and collected for Western blotting analysis.

### 2.6. Protein extraction for Western blotting

Cells were washed with cold phosphate-buffered saline and lysed in modified RIPA buffer consisting of RIPA solution, 1 mM sodium orthovanadate, 1 mM phenylmethylsulfonyl fluoride, and protease inhibitor cocktail 1x (cOmplete™ Protease Inhibitor Cocktail, Roche Diagnostics). Cell lysates were sonicated on ice for three cycles of 15 s sonication followed by 15 s rest on ice. The lysates were then centrifuged at 12,000 *g* for 15 minutes at 4 °C, and the supernatants were collected and stored at −20 °C. Protein concentration was determined using the Bradford assay.

For Western blot analysis, lysates were resuspended in Laemmli sample buffer and heated at 56 °C for 20 minutes. Proteins were then separated by SDS-PAGE under standard electrophoresis conditions and transferred to nitrocellulose membranes (Bio-Rad, Hercules, CA, USA). Immunoblot analysis was performed by incubating membranes overnight at 4 °C with primary antibodies against myosin heavy chain (MyHC), phospho-IRS1 (Tyr612), phospho-AKT (Ser473 and Thr308), total IRS1, total AKT, α-tubulin, and β-actin, all diluted in 5% BSA prepared in TBS-T buffer. Following primary antibody incubation, membranes were incubated with horseradish peroxidase-conjugated secondary antibodies (1:5000 dilution in 5% nonfat milk prepared in TBS-T buffer) for 1 h at room temperature. Detection of immunoreactive bands was carried out using the SuperSignal West Femto chemiluminescent substrate (Thermo Scientific, Rockford, IL, USA), and signal acquisition was performed with the ChemiDoc XRS+ imaging system (Bio-Rad Laboratories). Band intensities were quantified by densitometric analysis using Image Lab software (version 4.1, Bio-Rad). The antibodies used herein are listed in Table S1.

### 2.7. Measurement of mitochondrial respiration

Mitochondrial respiration was evaluated using the Seahorse XF Cell Mito Stress Test Kit (Agilent Technologies, Santa Clara, CA, USA) according to the manufacturer’s recommendations. Cells were seeded into Seahorse XF24 Cell Culture Microplates at a density of 3 x 10^3^ cells/well and cultured as described for the second treatment setup (Fig. 1B). Oxygen consumption rate (OCR) measurements were performed on Day 7.

Prior to the assay, cells were incubated in Seahorse XF Base Medium supplemented with 5 mM glucose, 1 mM sodium pyruvate, and 2 mM L-glutamine. OCR was measured under basal conditions and sequentially following injection of oligomycin (1 μM), FCCP (2 μM), and a mixture of rotenone (0.75 μM) and antimycin A (0.75 μM). The resulting OCR values were normalized to protein content determined using the BCA protein assay kit (Pierce, Thermo Fisher Scientific).

### 2.8. mRNA-seq processing and analysis

Total RNA was isolated using the NucleoSpin RNA kit (Macherey-Nagel, Germany) and quantified using a NanoDrop ND-1000 (Thermo Fisher Scientific). All RNA samples used for library preparation had RNA integrity numbers greater than 8 as assessed by an Agilent 2100 BioAnalyzer. At least 200 ng of high-quality RNA per sample and replicate were sent to Novogene (UK) Ltd. (United Kingdom) for poly-A-enriched library preparation and sequencing using the Illumina Novaseq X Plus platform with 150 bp paired-end reads.

The mRNA-seq data generated in this study have been deposited in the NCBI Gene Expression Omnibus (GEO) under accession number GSE356281. mRNA-seq count data were analyzed using DESeq2 (v1.48.1) in R (v4.5.1). Prior to analysis, genes with fewer than 10 counts in at least three samples were excluded. Counts were normalized for sequencing depth using the size factor estimation method implemented in DESeq2, and dispersion estimates were obtained using an empirical Bayes shrinkage approach. Differential expression analysis was performed using a generalized linear model that accounted for both treatment and batch effects (design = ∼ experiment + treatments) to adjust for inter-experimental variability. Statistical significance was assessed using Wald tests. Post hoc shrinkage of log_2_ fold change estimates was applied using the adaptive shrinkage method (ashr), particularly to improve the stability of estimates for genes with high variance. Multiple testing correction was performed using the Benjamini-Hochberg procedure, with independent filtering disabled to retain all tested genes (independentFiltering = FALSE). Ensembl gene annotations (symbols and descriptions) were retrieved using biomaRt (v2.74.0).

### 2.9. Data analysis

The GraphPad Prism 8.0 software (GraphPad Software, La Jolla, CA, USA) was used for statistical analyses. Data are presented as the mean ± SEM. Statistical analyses were performed using Student’s t-test, one-way ANOVA, or two-way ANOVA as described in the figure legends. *p* values ≤ 0.05 were considered statistically significant.

## 3. Results

### 3.1. MDC effects on differentiated myotubes – Experimental setup 1

We first assessed the impact of the six MDCs on fully differentiated C2C12 myotubes (Fig. 1), an experimental setup designed to evaluate the direct effects of MDCs independent of potential influences on myogenic differentiation.

#### 3.1.1. Insulin signaling

To assess whether the different chemicals could affect insulin signaling, differentiated myotubes were treated with vehicle or two concentrations of each MDC for two days and subsequently stimulated with insulin (see Fig. 1A). Subsequently, we examined the ability of insulin to induce phosphorylation of IRS1 at Tyr^612^ (p-IRS1^612^) and AKT at two different residues, namely Ser^473^ (p-AKT^473^) and Thr^308^ (p-AKT^308^), which provide an integrated measure of insulin sensitivity and downstream signaling capacity (Fig. 2, Fig. S1). Following insulin stimulation with submaximal (10 nM) and maximal concentrations (100 nM), we observed that treatment with 1 μM PFOA led to a 70% reduction in phosphorylation of AKT at Thr^308^, while no significant changes were observed in p-AKT^473^ or p-IRS1^612^ levels (Fig. 2A-C). Cells exposed to 1 μM TCS exhibited a 55% decrease in the expression of p-IRS1^612^, with no effect on AKT phosphorylation (Fig. S1A-C). Of note, changes induced by PFOA and TCS were observed at 100 nM insulin. In contrast, exposure to 1 nM DDE resulted in increased p-AKT^473^ and p-AKT^308^, with increases ranging from 1.3- to 2.5-fold. However, only treatment with 1 nM DDE significantly enhanced p-AKT^473^ levels in response to 10 nM insulin (Fig. S1E-F). Finally, exposure to BPA (Fig. 2 D-F), TPP (Fig. S1G-I), and TBT (Fig. S1J-L) had no statistically significant effects on the phosphorylation of IRS1 or AKT.

**Figure 2.**
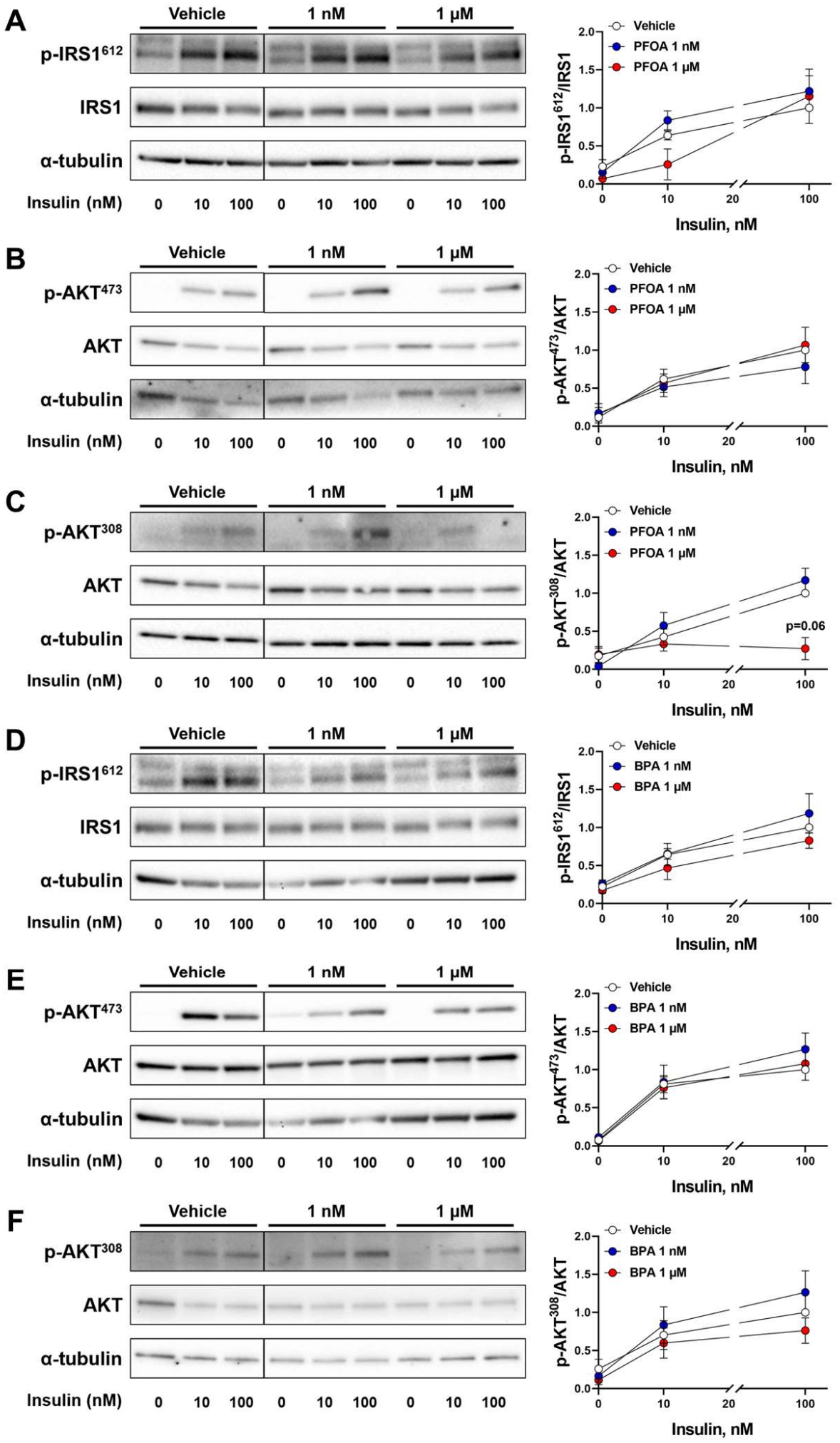
Insulin signaling pathway upon MDC exposure. After differentiation, C2C12 myotubes were treated with vehicle (DMSO) or different concentrations of PFOA (A-C) or BPA (D-F) for 48 h. Protein expression was measured by Western blot. Representative images and densitometry results are presented for p-IRS1^612^ (A,D), p-AKT^473^ (B,E), and p-AKT^308^ (C,F). Values were normalized to total protein (IRS1 or AKT), and then to vehicle-treated cells stimulated with 100 nM insulin (considered as 1). Data are shown as means ± SEM of 3-8 independent experiments.

#### 3.1.2. ROS production

Since it has been shown that several MDCs may lead to oxidative stress in skeletal muscle (Marroqui et al., 2018), we assessed intracellular ROS production upon MDC exposure in C2C12 myotubes (Fig. S2). Among the six MDCs tested, only TPP at 1 μM induced a statistically significant increase in ROS levels, showing a 1.3-fold rise compared to vehicle-treated cells (Fig. S2E). Treatment with 1 nM and 1 μM TBT also led to a 30-60% increase in ROS production, but this change did not reach statistical significance (Fig. S2F). PFOA, BPA, TCS, and DDE did not affect ROS production at 1 nM and 1 μM (Fig. S2A-D).

### 3.2. MDC effects during myotube differentiation – Experimental setup 2

Next, we evaluated the effects of the six MDCs on C2C12 cells exposed throughout the myogenic differentiation process, with chemical treatment initiated at the beginning of differentiation (Fig. 1B), allowing us to distinguish differentiation-associated effects from those observed in mature myotubes.

#### 3.2.1. MyHC expression

We first measured the expression of MyHC, a commonly used marker of muscle cell differentiation (Brown et al., 2012; Huang et al., 2016). As expected, in vehicle-treated cells, MyHC levels gradually increased during myotube differentiation, reaching levels 40-100-fold higher on Day 7 compared to Day 0 (Fig. 3). Beginning on Day 5, all six MDCs inhibited MyHC expression to some extent, with reductions ranging from 60% (BPA, Fig. 3B) to 90% (DDE, Fig. 3D) at their highest concentration. By Day 7, this inhibitory effect was statistically significant for all compounds. Treatment with 1 μM PFOA had the mildest effect, decreasing MyHC levels by nearly 65% relative to vehicle-treated cells (Fig. 3A), whereas 1 μM TCS, 1 μM TPP, and 100 nM TBT almost completely suppressed MyHC expression (>90% inhibition; Fig. 3C,E,F).

**Figure 3.**
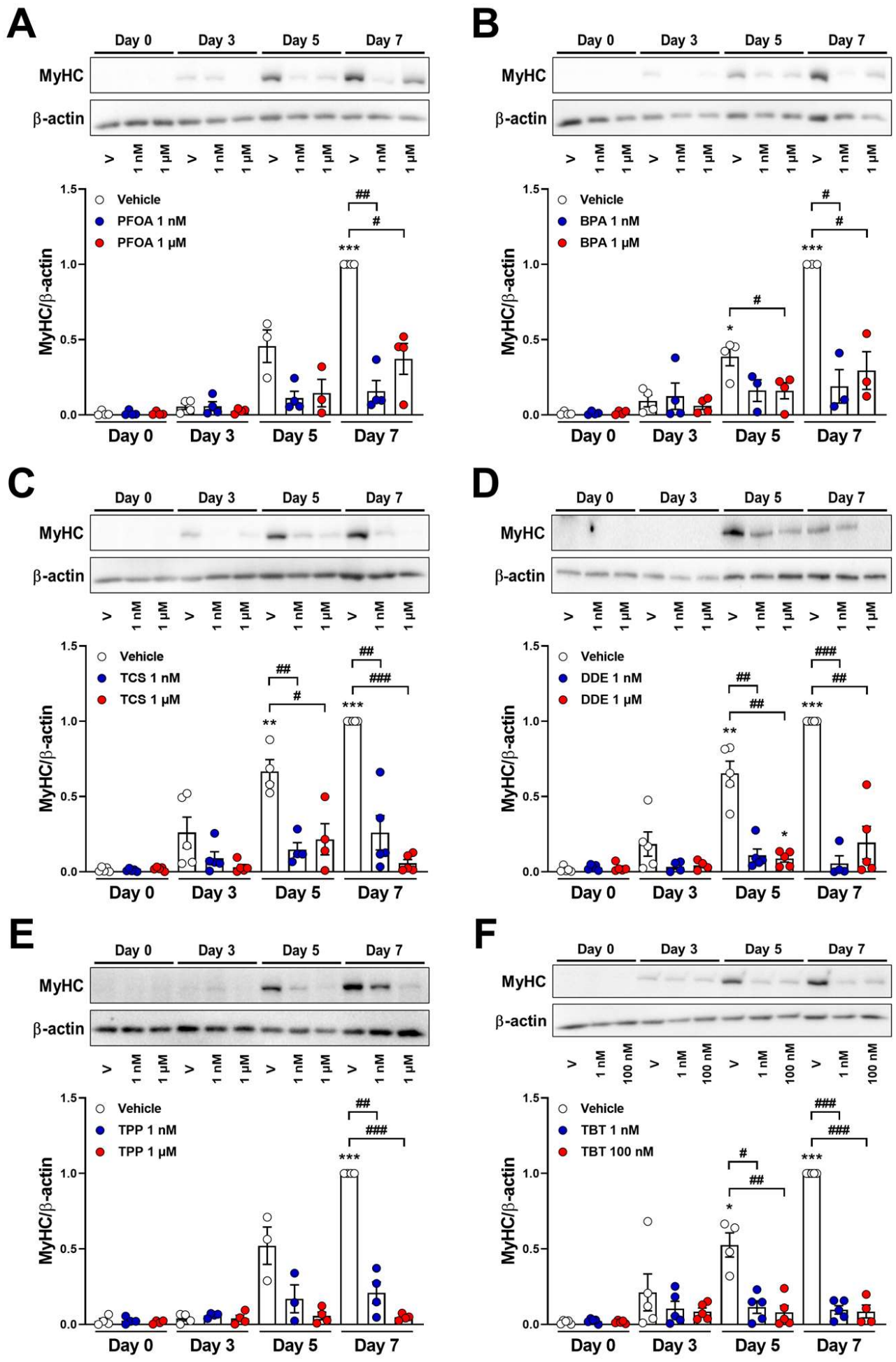
MyHC expression upon MDC exposure. C2C12 cells were treated with vehicle (V, DMSO) or different concentrations of PFOA (A), BPA (B), TCS (C), DDE (D), TPP (E), or TBT (F) throughout the differentiation process. Protein expression was measured by Western blot. Representative images and densitometry results are presented for MyHC. Values were normalized to β-actin, and then to vehicle-treated cells at Day 7 (considered as 1). Data are shown as means ± SEM of 3-5 independent experiments (each dot represents an independent experiment). *p ≤ 0.05, **p ≤ 0.01, and ***p ≤ 0.001 vs. the respective treatment at Day 0. ^#^p ≤ 0.05, ^##^p ≤ 0.01, ^###^p ≤ 0.001 as indicated by bars. Two-way ANOVA.

#### 3.2.2. Insulin signaling

Next, we investigated whether the six MDCs tested could disrupt insulin signaling when cells were treated during myotube development. As shown in Fig. 4 and Fig. S3, except for DDE, the other five chemicals induced statistically significant alterations in at least one of the three insulin signaling markers evaluated, compared with vehicle-treated cells. Treatment with 1 μM PFOA increased p-AKT^473^ expression by 30% and 80% at both 10 and 100 nM insulin, respectively. In addition, at a maximal insulin concentration, 1 nM PFOA induced a 1.5-fold increase in p-AKT^473^ expression (Fig. 4B). Interestingly, cells treated with 1 nM or 1 μM PFOA also showed augmented AKT phosphorylation at Thr^308^ (1.3- to 1.7-fold) at both 10 and 100 nM insulin. However, these changes did not reach statistical significance (Fig. 4C). At 100 nM insulin, 1 nM BPA appeared to increase all three markers, although only the changes in p-IRS1^612^ (1.5-fold increase) and p-AKT^473^ (1.9-fold increase) reached statistical significance (Fig. 4D,E). Though TCS exposure induced a 30-50% increase in AKT phosphorylation at Ser^473^ and Thr^308^, only treatment with 1 nM TCS at 10 nM insulin reached statistical significance for p-AKT^308^ (Fig. S3B,C). TPP at 1 nM increased phosphorylation of AKT at Ser^473^ (1.7-fold) and Thr^308^ (1.4-fold) at 10 and 100 nM insulin, respectively, whereas 1 μM TPP induced a 1.4-fold increase in p-AKT^308^ expression that was not statistically significant (Fig. S3H,I). Finally, exposure to 100 nM TBT led to a 1.7-fold increase in p-AKT^473^ expression at both 10 and 100 nM insulin. Moreover, a 50% increase in AKT phosphorylation at Ser^473^ was observed in cells treated with 1 nM TBT following stimulation with 100 nM insulin (Fig. S3J). As noted above, DDE treatment did not produce any considerable changes in IRS1 or AKT phosphorylation (Fig. S3D-F).

**Figure 4.**
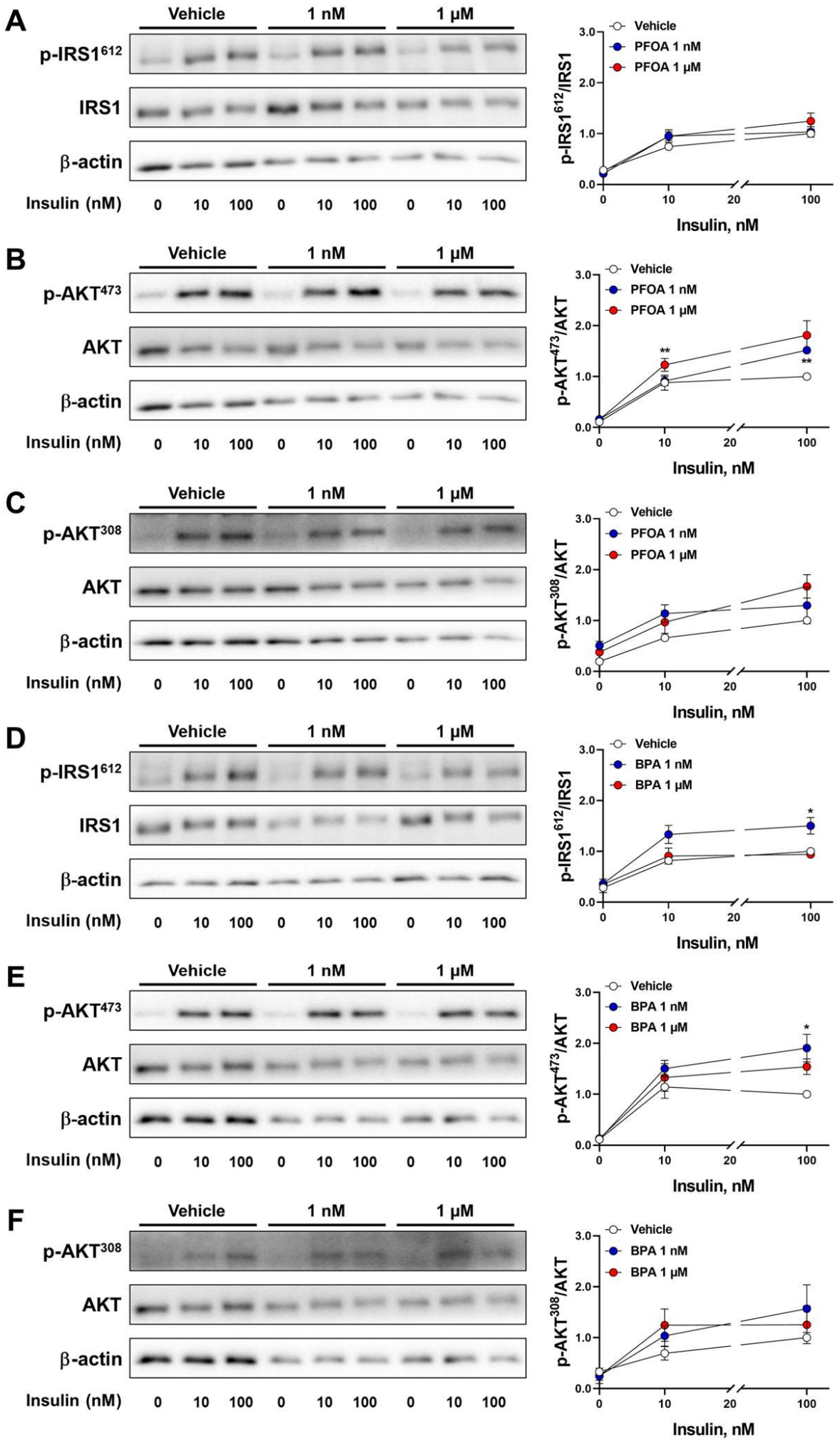
Insulin signaling pathway upon MDC exposure. C2C12 cells were treated with vehicle (DMSO) or different concentrations of PFOA (A-C) or BPA (D-F) throughout the differentiation process. Protein expression was measured by Western blot. Representative images and densitometry results are presented for p-IRS1^612^ (A,D), p-AKT^473^ (B,E), and p-AKT^308^ (C,F). Values were normalized to total protein (IRS1 or AKT), and then to vehicle-treated cells stimulated with 100 nM insulin (considered as 1). Data are shown as means ± SEM of 4 independent experiments. *p ≤ 0.05, *p ≤ 0.01 vs. Vehicle. Two-way ANOVA.

#### 3.2.3. Mitochondrial respiration

Due to the role played by mitochondria in myotube development (Wagatsuma and Sakuma, 2013), we measured OCR in C2C12 cells. None of the six chemicals altered any of the mitochondrial parameters evaluated, namely basal respiration, ATP production-linked respiration, proton leak (i.e. uncoupled respiration), maximal respiration, and spare respiratory capacity (Fig. 5, Fig. S4).

**Figure 5.**
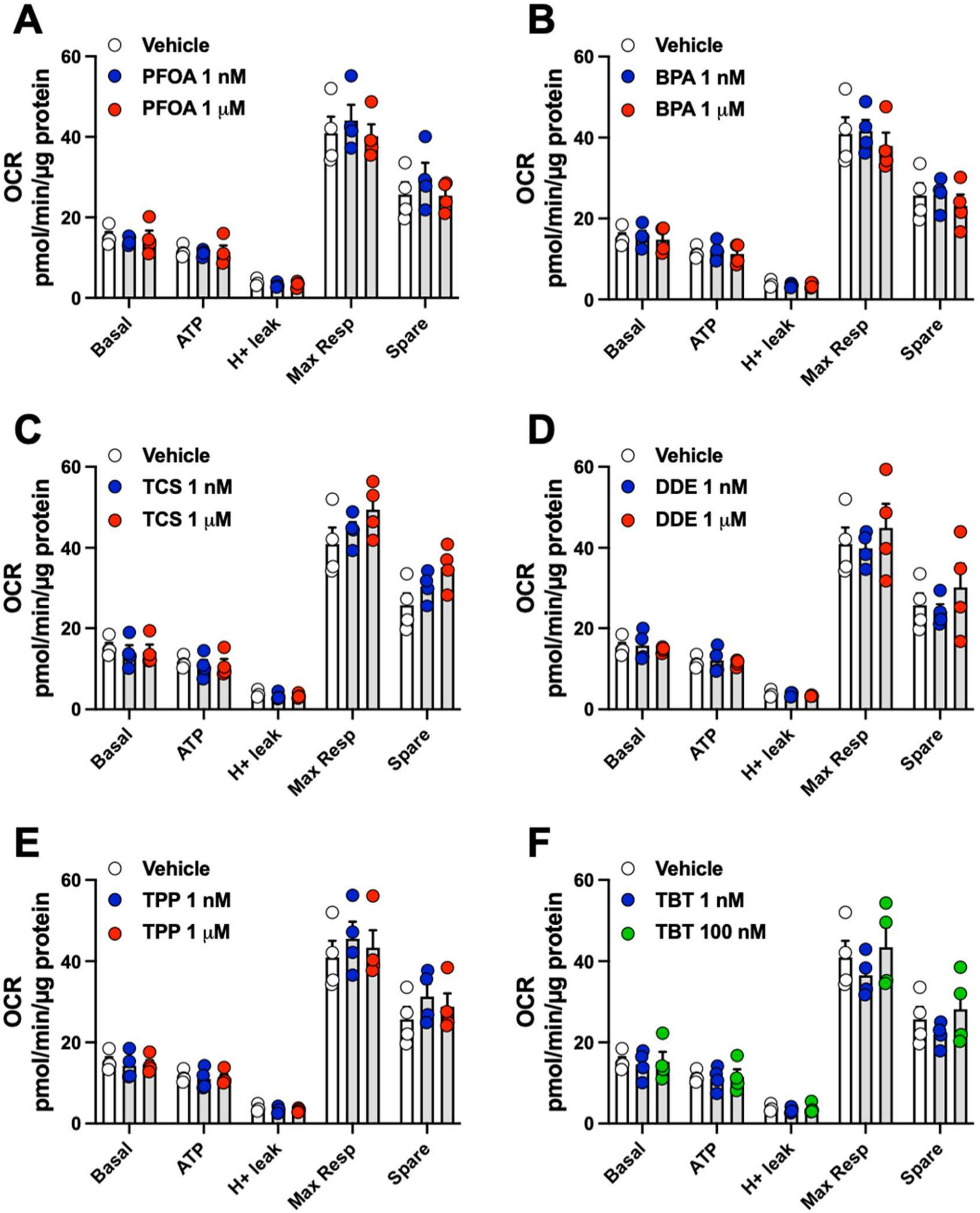
Mitochondrial oxygen consumption upon MDC exposure. C2C12 cells were treated with vehicle (DMSO) or different concentrations of PFOA (A), BPA (B), TCS (C), DDE (D), TPP (E), or TBT (F) throughout the differentiation process. Oxygen consumption rates (OCR) related to basal respiration (*Basal*), ATP production (*ATP*), proton leak (*H^+^ leak*), maximal respiration (*Max Resp*), and spare respiratory capacity (*Spare*) were normalized to protein content. Data are shown as means ± SEM of 4 independent experiments (each dot represents an independent experiment).

#### 3.2.4. ROS production

In the second experimental setup, intracellular ROS levels remained unchanged following exposure to any of the tested MDCs. Although slight increasing trends were observed for some exposures, these changes were not statistically significant. For instance, at 1 nM, all six compounds induced ROS production by 30-45%; however, at the higher concentration, these changes were more scattered, varying from 20% (1 μM DDE) to nearly 70% (100 nM TBT) (Fig. S5).

#### 3.2.5. mRNA-seq

Finally, to provide an unbiased transcriptional context for the functional alterations observed upon MDC exposure during myotube differentiation, we treated cells with each MDC at 1 nM during seven days of differentiation and performed global gene expression profiling using mRNA-seq (Fig. 6, Fig. S6, Table S2-S7).

**Figure 6.**
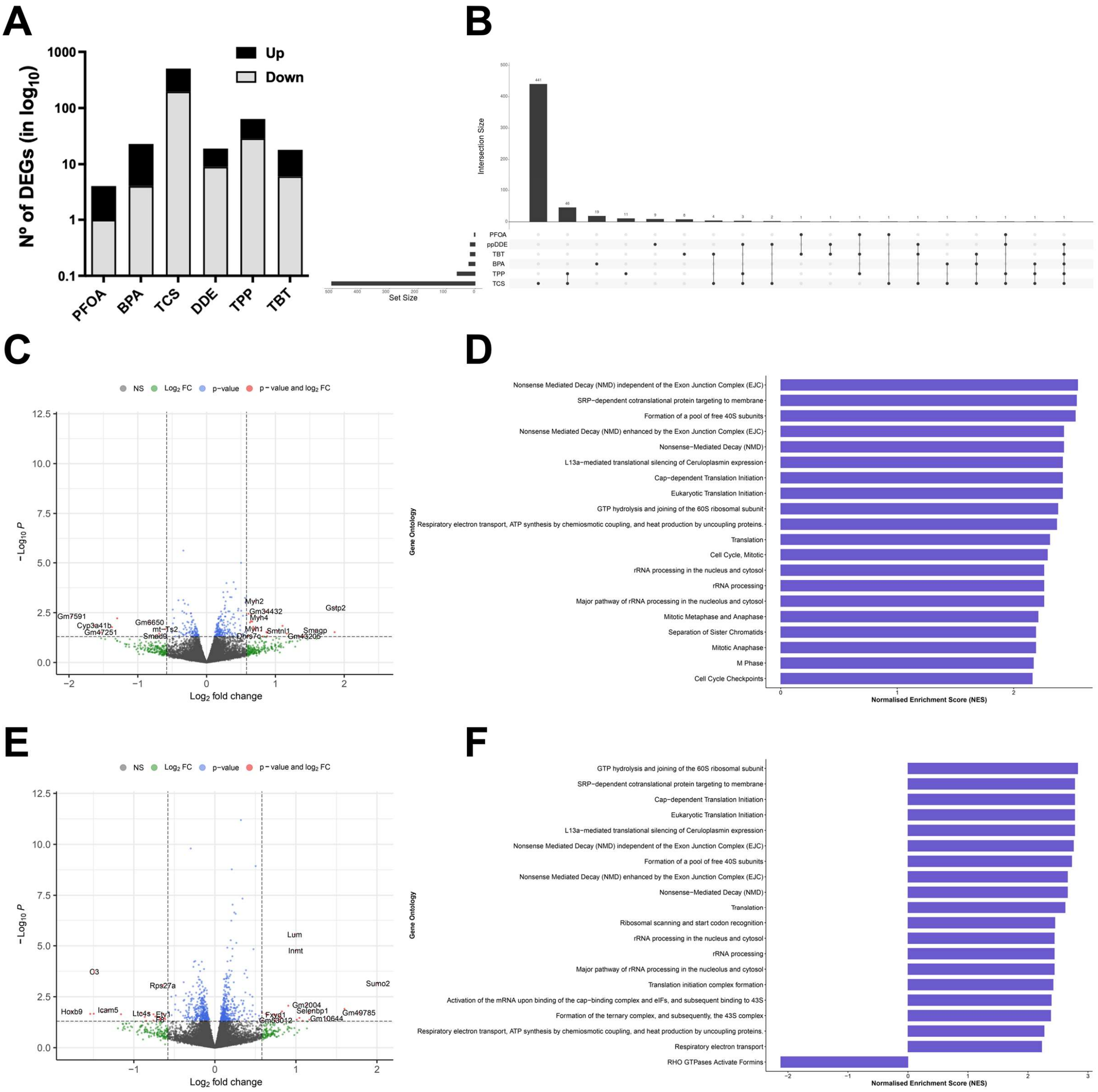
Transcriptomic landscape of C2C12 myotubes upon MDC exposure. C2C12 cells were treated with vehicle (DMSO) or 1 nM of each MDC, BPA, TBT, PFOA, TPP, TCS, or DDE, throughout the differentiation process. Total RNA was extracted and mRNA-seq analysis performed. (A) Stacked bar graph shows the number of differentially expressed genes (DEGs) identified from each treatment compared to vehicle-treated cells. (B) UpSet plot indicates the numbers of the common and specific DEGs among different compounds. (C,E) Volcano plot displays the distribution of significant DEGs in cells treated with PFOA (C) or BPA (E). Downregulated and upregulated DEGs are represented with red dots. (D,F) A GSEA analysis of all expressed genes with the Reactome database shows enriched and depleted gene sets in cells treated with PFOA (D) or BPA (F). Selected pathways are shown as bar plots with normalized enrichment scores on the x-axis.

Differential gene expression analysis revealed a clear heterogeneity in the transcriptional impact of the tested compounds. TCS induced the largest number of DEGs (504: 307 upregulated and 197 downregulated), followed by TPP (64: 35 upregulated and 29 downregulated) (Fig. 6A, Fig. S6A,E). BPA, DDE, and TBT caused relatively modest effects, with 23 (19 upregulated, 4 downregulated), 18 (12 upregulated, 6 downregulated), and 19 DEGs (10 upregulated, 9 downregulated), respectively (Fig. 6A,E, Fig. S6C,G). In contrast, PFOA showed minimal transcriptional changes, with only four significant DEGs detected (3 upregulated, 1 downregulated) (Fig. 6A,C). A comparative analysis demonstrated that most DEGs were compound-specific, although a limited number of genes were shared across multiple MDCs (Fig. 6B, Table S8). Notably, *Thbd* was commonly deregulated by BPA, DDE, TCS, TPP, and TBT, while *Ptgs2* was altered by PFOA, TCS, TPP, and DDE. Additionally, *Casp12*, *Inhbb*, and *Tfrc* were shared among TCS-, DDE-, and TPP-treated cells. These findings indicate the coexistence of divergent and convergent transcriptional responses despite the overall heterogeneity observed across MDCs (Table S8).

To determine whether gene-level differences extended to functional pathways, we performed gene set enrichment analysis (GSEA) independently for each chemical using the Reactome database. Distinct enrichment profiles were observed across treatments. PFOA and BPA were primarily associated with pathways related to translational regulation and RNA surveillance (Fig. 6D,F), whereas TCS and TPP were mainly enriched for cell-cycle-related processes (Fig. S6B,F). TBT showed preferential enrichment of pathways linked to cellular stress responses (Fig. S6H). Notably, mitochondrial pathways, especially aerobic respiration and respiratory electron transport, were enriched in cells treated with all MDCs but TPP (Fig. 6, Fig. S6). Taken together, although certain general biological processes appeared in more than one treatment, the dominant enriched pathways differed between compounds, indicating divergent transcriptional response patterns.

## 4. Discussion

Environmental MDCs have been increasingly recognized as contributors to metabolic disorders through disruption of cellular differentiation and metabolic regulation in key tissues (La Merrill et al., 2025). Here, we investigated six MDCs in C2C12 cells using complementary exposure paradigms targeting either differentiated myotubes or the differentiation process itself. Across both approaches, impaired myogenic differentiation emerged as the most consistent effect, whereas alterations in insulin signaling, oxidative stress, and mitochondrial respiration were limited or compound-dependent. These findings identify myogenic differentiation as an endpoint for detecting MDC-induced effects in skeletal muscle cells.

Because the two experimental approaches targeted distinct developmental stages, our discussion focuses primarily on *in vitro* studies, which facilitate the distinction between effects on mature myotubes and those occurring during myogenesis.

### 4.1 MDC effects on differentiated myotubes

In our first experimental approach, we studied the acute effects of MDCs on mature muscle cells. From the perspective of screening method development, this setup is relevant because it focuses on a stable, fully differentiated myotube phenotype, approximating the metabolic state of mature skeletal muscle, and requires only a short exposure period of 48 h.

#### Insulin signaling

Overall, exposure to the selected MDCs did not markedly alter insulin signaling in differentiated myotubes. While PFOA, TCS, and DDE affected phosphorylation of individual signaling proteins, BPA, TBT, and TPP showed no effects. Notably, PFOA, TCS, and DDE each affected a single part of the pathway (i.e., p-IRS1^612^, p-AKT^473^, or p-AKT^308^), suggesting subtle, site-specific modulation rather than a generalized disruption of insulin responsiveness.

The absence of BPA effects is consistent with findings in L6 myotubes, where exposure to <10 µM BPA for 24 h did not change insulin-induced AKT^473^ phosphorylation or glucose uptake (Ahmed et al., 2020). In contrast, BPA concentrations ranging from 0.1 to 100 nM, considered human-relevant exposure levels, reduced basal AKT^473^ phosphorylation and IRS1 expression in another study (Ke et al., 2025), a discrepancy likely explained by the different endpoints evaluated, as we measured insulin-stimulated signaling whereas Ke et al. assessed basal activity.

For TBT, our findings agree with Chiu et al. (Chiu et al., 2023), who also reported no changes in p-AKT^473^ levels at 100 nM, whereas reduced AKT473 phosphorylation was observed only at higher concentrations (200-500 nM), indicating a concentration-dependent response.

#### ROS production

Although some MDCs have been reported to induce oxidative stress in skeletal muscle and other cell types (Cui et al., 2025; Im et al., 2022), exposure to the tested compounds did not consistently affect ROS production in differentiated C2C12 myotubes. Only TPP at 1 µM significantly increased intracellular ROS levels. For BPA and DDE, our findings agree with studies in L6 myotubes showing no changes in oxidative stress markers after exposure to BPA (<10 µM) or DDE (up to 10 µM) for 24 h (Ahmed et al., 2020; Chehade et al., 2022). In contrast, BPA-induced ROS generation has been reported in C2C12 myoblasts exposed to 150 µM BPA for 6 h (Liu et al., 2021), suggesting that differences in cell differentiation status, concentration, and exposure duration may account for the discrepancy.

### 4.2 MDC effects during myotube differentiation

In the second experimental setup, C2C12 cells were exposed to MDCs throughout differentiation to assess whether interference with myogenesis would reveal effects not detected after acute exposure of mature myotubes. This exposure window may be particularly sensitive because myogenesis involves extensive transcriptional and metabolic remodeling, including the establishment of insulin-responsive signaling (Al-Khalili et al., 2004). In this context, MDC-induced alterations during differentiation may persist in mature myotubes. Such effects are especially relevant given that disruption of metabolic cell development and function has been proposed as a key characteristic of MDCs (La Merrill et al., 2025).

#### Myocyte differentiation

MyHC is a well-established marker of myogenic differentiation and a useful endpoint to assess MDC interference with myogenesis. Consistent with previous reports showing that bisphenols and dioxins impair myogenic differentiation and reduce MyHC expression (Cui et al., 2025; Jing et al., 2020; Xie et al., 2018; Yang et al., 2025), all six chemicals, both test concentrations, decreased MyHC levels compared with vehicle-treated cells. For BPA, our findings agree with previous studies demonstrating impaired C2C12 and L6 differentiation following exposure to BPA concentrations ranging from 1 nM to >10 μM, accompanied by reduced expression of MyHC and myogenic regulators, including MyoD1 (Myogenic Differentiation 1), myogenin, and MEF2A (Myocyte Enhancer Factor 2A) (Go et al., 2018; Gu et al., 2024; Kasongo et al., 2022; Pitchakarn et al., 2025; Tipbunjong et al., 2024). Our results for TBT are also consistent with previous observations in C2C12 cells showing reduced myogenic differentiation and lower expression of myogenin and MyHC following exposure to 0.01-0.1 μM TBT (Chiu et al., 2023).

Although direct evidence in skeletal muscle is lacking for PFOA, TPP, TCS, and DDE, these compounds have been reported to alter cellular differentiation programs in other cellular models, including mesenchymal stem cells and preadipocytes (Mangum et al., 2015; Molonia et al., 2026; Ren et al., 2025; Szychowski et al., 2025; Tachachartvanich et al., 2024). While these observations do not establish a direct mechanism in skeletal muscle, they support the broader concept that MDCs can interfere with cell fate decisions and differentiation processes across multiple cell types. *Insulin signaling*: In contrast to acute treatment of differentiated myotubes, MDC exposure during differentiation produced more pronounced effects on insulin-responsive signaling. BPA, PFOA, TCS, and TBT altered the phosphorylation of at least one marker, with the most consistent changes observed for AKT.

Differences between AKT phosphorylation at Ser^473^ and Thr^308^ were particularly evident. While several chemicals increased Ser^473^ phosphorylation, changes at Thr^308^ were smaller and often not statistically significant. As these two residues are regulated by distinct kinases, with phosphorylation at Thr^308^ mediated by PDK1 and phosphorylation at Ser^473^ primarily controlled by mTORC2 (Manning and Toker, 2017; Sarbassov et al., 2005), these findings suggest that MDC exposure does not uniformly affect the canonical insulin signaling pathway. Although AKT phosphorylation is frequently used as a surrogate marker of insulin responsiveness, the limited effects observed at Thr^308^ do not support a major impairment of insulin signaling. Instead, the increase in Ser^473^ phosphorylation, together with the reduced myogenic differentiation observed in MDC-exposed cells, may reflect alterations in differentiation-related signaling regulated by mTORC2 rather than changes in insulin sensitivity per se.

For BPA, our findings contrast with the lack of AKT modulation reported after exposure to 10 μM BPA (Jing et al., 2020), but agree with studies showing enhanced AKT phosphorylation at lower concentrations and impaired activation at higher doses (e.g., ≥1 μM) (Kasongo et al., 2022; Pitchakarn et al., 2025).

Overall, these results indicate that exposure during differentiation increases the susceptibility of skeletal muscle cells to MDC-induced alterations in AKT signaling and highlight the importance of assessing both AKT phosphorylation sites when interpreting chemical effects on insulin-responsive pathways.

### Mitochondrial respiration

MDC exposure during differentiation did not alter the mitochondrial parameters assessed in this study. This finding is consistent with previous reports showing that BPA does not affect mitochondrial respiration in L6 myotubes following exposure to 1 nM-10 µM BPA (Ahmed et al., 2020; Kasongo et al., 2022), although effects have been reported at substantially higher concentrations (Ahmed et al., 2020; Liu et al., 2021). Similarly, despite reports of a non-monotonic response in differentiated L6 myotubes, where DDE increased maximal respiration at 100 nM but reduced it at 1-10 µM (Chehade et al., 2022), no changes were detected under our experimental conditions. These results suggest that MDC-induced impairment of myogenic differentiation can occur in the absence of detectable changes in mitochondrial respiration.

*ROS production*: Consistent with the absence of effects on mitochondrial respiration, MDC exposure during differentiation did not alter ROS production. This result agrees with previous studies reporting no effect of BPA on ROS levels in L6 myotubes and H9c2 cells across a broad concentration range (Escarda-Castro et al., 2021; Kasongo et al., 2022). Although increased ROS production has been reported for bisphenol analogs and under other experimental conditions (Cui et al., 2025), direct comparisons remain limited because most studies have focused on acute exposure in fully differentiated cells rather than exposure throughout myogenesis.

### Transcriptomic analyses

Overall, transcriptomic responses varied substantially among the tested compounds, with TCS and PFOA producing the strongest and weakest effects, respectively.

Compared with previous *in vivo* studies reporting extensive BPA-induced transcriptional alterations in skeletal muscle following chronic BPA exposure (50 mg/kg/day for 6 weeks or 0.5-5 μg/kg/day during development), including enrichment of inflammatory and insulin-signaling pathways (Gu et al., 2024; Ke et al., 2025), BPA exposure in our model elicited a more restricted response centered on translational control, RNA surveillance, and mitochondrial pathways. This difference likely reflects the absence of systemic influences in the *in vitro* setting.

A key observation was that reduced MyHC expression, the most consistent molecular phenotype across all six MDCs, was not proportional to the magnitude or nature of the transcriptomic response. Compounds inducing relatively few DEGs impaired MyHC expression to a similar extent as those producing broader transcriptional alterations, and this phenotype was not consistently associated with enrichment of canonical myogenic pathways. Thus, impaired differentiation was not necessarily reflected by extensive transcriptional disruption at the analyzed endpoint.

Despite the largely compound-specific transcriptional signatures, a small number of DEGs were shared across multiple MDCs. For example, *Thbd* and *Ptgs2* were commonly deregulated by five and four compounds, respectively, while *Casp12*, *Inhbb*, and *Tfrc* were shared among three treatments. These findings suggest that certain molecular responses may be common to distinct MDCs despite the overall heterogeneity of their transcriptomic effects. Whether these shared targets contribute to the impaired myogenic differentiation observed across treatments remains to be determined.

Reactome-based GSEA further highlighted MDC-specific responses, including enrichment of cell-cycle pathways in PFOA-, TPP-, and TCS-treated cells. Because terminal myogenic differentiation requires stable cell-cycle withdrawal (Lassar et al., 1994; Walsh and Perlman, 1997), persistence of mitotic programs may be compatible with impaired differentiation, although cell-cycle dynamics were not directly assessed.

Despite enrichment of mitochondrial pathways, no changes in oxygen consumption were detected, indicating that transcriptional responses did not translate into measurable alterations in mitochondrial respiration. Such divergence is not unexpected, given the multiple layers of regulation controlling mitochondrial function beyond gene expression (Tang et al., 2020; Vercellino and Sazanov, 2022). Thus, it is likely that a more prolonged treatment with the MDCs might be necessary to alter mitochondrial respiration.

Together, these findings suggest that transcriptomic profiling alone may be insufficient for reliable MDC identification in screening assays. Instead, RNA-seq appears most useful for mechanistic characterization after biological activity has been established, and integration with functional and phenotypic endpoints will likely improve hazard identification.

### 4.3 In vivo vs in vitro studies

A critical question is how the present findings relate to *in vivo* studies linking MDC exposure to impaired glycemic control and insulin resistance. BPA exposure, for example, has been associated with reduced AKT phosphorylation, decreased GLUT4 expression, and altered glucose homeostasis in skeletal muscle (Batista et al., 2012; Ke et al., 2025; Mullainadhan et al., 2017). In contrast, BPA produced limited effects on insulin-responsive signaling in differentiated myotubes and increased AKT phosphorylation following exposure during differentiation. Similar increases in AKT phosphorylation have been reported previously after BPA exposure and interpreted as compensatory responses rather than improvements in insulin sensitivity (Ahmed et al., 2020; Kasongo et al., 2022). These differences likely reflect the distinct biological complexity of *in vivo* and *in vitro* systems. Systemic insulin resistance is a multifactorial process involving hormonal regulation and inter-organ communication, with contributions from metabolic and inflammatory signals originating in different tissues (Gancheva et al., 2018; Petersen and Shulman, 2018). Although isolated muscle cell models can reproduce specific cell-autonomous mechanisms of insulin resistance, they cannot fully capture the systemic metabolic environment, including endocrine and paracrine signals from other metabolically relevant tissues. Accordingly, MDC-induced alterations in adipose tissue, liver, pancreas, or other organs may indirectly contribute to skeletal muscle dysfunction *in vivo*, consistent with the ability of MDCs to disrupt metabolic regulation across multiple tissues and biological pathways (La Merrill et al., 2025). Furthermore, the chronic metabolic and inflammatory conditions associated with systemic insulin resistance may not be adequately represented under standard cell culture conditions.

Notably, the most consistent effect observed across all compounds was impaired myogenic differentiation, whereas mitochondrial respiration, ROS production, and insulin signaling were comparatively variable. This suggests that C2C12 cells may be particularly suited to detect early disruptions in myogenic programming, while more complex models are required to fully reproduce the mechanisms leading to insulin resistance.

Although C2C12 cells do not fully reproduce the complexity of systemic insulin resistance, they appear to be a fit-for-purpose model for detecting disruption of myogenic differentiation. In this context, MyHC expression emerged as the most responsive endpoint, consistently revealing biological activity across all tested MDCs. Although the assay requires seven days, its duration is comparable to that of established differentiation-based assays used to assess the metabolism-disrupting potential of chemicals (Kassotis et al., 2021; Ren et al., 2025). Therefore, the C2C12 differentiation model may be useful as an initial screening approach to identify and prioritize chemicals that interfere with myogenic differentiation before more comprehensive mechanistic or in vivo testing (Gelbke et al., 2004).

## 5. Conclusions

In summary, MDC exposure consistently reduced MyHC expression in differentiating C2C12 cells, suggesting that myogenic differentiation is particularly susceptible to chemical disruption. In contrast, effects on insulin-responsive signaling, oxidative stress, and mitochondrial respiration were limited or compound-dependent under the conditions tested. Transcriptomic analyses revealed largely chemical-specific responses, suggesting that similar phenotypic outcomes may arise from distinct molecular mechanisms. Overall, our findings support the potential use of the C2C12 differentiation model as an initial screening assay to identify and prioritize chemicals with the potential to disrupt myogenic differentiation, while highlighting the value of integrating phenotypic and transcriptomic approaches for mechanistic characterization and hazard assessment.

## Acknowledgements

The authors thank Beatriz Bonmati Botella, Maria Luisa Navarro, and Salomé Ramon for their excellent technical assistance.

## CRediT authorship contribution statement

**Reinaldo Sousa dos Santos**: Conceptualization, Supervision, Methodology, Investigation, Data curation, Formal analysis, Visualization, Project administration, Resources, Writing – original draft, Writing – review and editing

**Ana Maria Sempere Bonete**: Investigation, Formal analysis, Writing – review & editing

**Julie Massart**: Investigation, Formal analysis, Writing – review & editing

**Daniel Guzman-Llorens**: Investigation, Formal analysis, Writing – review & editing

**Juliette Legler:** Funding acquisition, Writing – review & editing

**Bernard Fromenty**: Formal analysis, Writing – review & editing

**Laura Marroqui**: Investigation, Formal analysis, Writing – review & editing

**Jorke Kamstra:** Investigation, Data curation, Formal analysis, Writing – review & editing

**Angel Nadal**: Conceptualization, Supervision, Formal analysis, Funding acquisition, Project administration, Resources, Writing – original draft, Writing – review and editing

All authors reviewed, edited, and approved the final version of the manuscript. RSdS and AN are the guarantors of this work and take responsibility for the integrity of the data and the accuracy of the data analysis.

## Declaration of generative AI and AI-assisted technologies in the writing process

During the preparation of this work, the authors used Microsoft Copilot to improve the language and readability of the manuscript. After using this tool, the authors reviewed and edited the content as needed, and they take full responsibility for the content of the publication.

## Data availability

All data supporting the findings of this study are included in the main manuscript and its supplementary material or are available from the corresponding authors upon reasonable request. The mRNA-seq datasets generated in this study have been deposited in GEO under accession number GSE356281.

## References

Abdelmoez, A.M., Sardón Puig, L., Smith, J.A.B., Gabriel, B.M., Savikj, M., Dollet, L., Chibalin, A.V., Krook, A., Zierath, J.R., Pillon, N.J., 2020. Comparative profiling of skeletal muscle models reveals heterogeneity of transcriptome and metabolism. American Journal of Physiology-Cell Physiology 318, C615–C626. 10.1152/ajpcell.00540.2019

Ahmed, F., Chehadé, L., Garneau, L., Caron, A., Aguer, C., 2020. The effects of acute BPA exposure on skeletal muscle mitochondrial function and glucose metabolism. Molecular and Cellular Endocrinology 499, 110580. 10.1016/j.mce.2019.110580

Al-Khalili, L., Krämer, D., Wretenberg, P., Krook, A., 2004. Human skeletal muscle cell differentiation is associated with changes in myogenic markers and enhanced insulin-mediated MAPK and PKB phosphorylation. Acta Physiologica Scandinavica 180, 395–403. 10.1111/j.1365-201X.2004.01259.x

Batista, T.M., Alonso-Magdalena, P., Vieira, E., Amaral, M.E.C., Cederroth, C.R., Nef, S., Quesada, I., Carneiro, E.M., Nadal, A., 2012. Short-term treatment with Bisphenol-A leads to metabolic abnormalities in adult male mice. PLoS ONE 7. 10.1371/journal.pone.0033814

Brown, D.M., Parr, T., Brameld, J.M., 2012. Myosin heavy chain mRNA isoforms are expressed in two distinct cohorts during C2C12 myogenesis. J Muscle Res Cell Motil 32, 383–390. 10.1007/s10974-011-9267-4

Chehade, L., Khouri, H., Malatier--Ségard, J., Caron, A., Mauger, J.-F., Chapados, N.A., Aguer, C., 2022. Acute exposure to environmentally relevant levels of DDT alters muscle mitochondrial function in vivo in rats but not in vitro in L6 myotubes: A pilot study. Toxicology Reports 9, 487–498. 10.1016/j.toxrep.2022.03.004

Chiu, H.-C., Yang, R.-S., Weng, T.-I., Chiu, C.-Y., Lan, K.-C., Liu, S.-H., 2023. A ubiquitous endocrine disruptor tributyltin induces muscle wasting and retards muscle regeneration. Journal of Cachexia, Sarcopenia and Muscle 14, 167–181. 10.1002/jcsm.13119

Cui, M., Tzioufa, F., Bruton, J., Westerblad, H., Munic Kos, V., 2025. The impact of bisphenol AF on skeletal muscle function and differentiation *in vitro*. Toxicology in Vitro 103, 105975. 10.1016/j.tiv.2024.105975

DeFronzo, R.A., Tripathy, D., 2009. Skeletal Muscle Insulin Resistance Is the Primary Defect in Type 2 Diabetes. Diabetes Care 32, S157–S163. 10.2337/dc09-S302

Dodson, R.E., Eede, N.V.D., Covaci, A., Perovich, L.J., Brody, J.G., Rudel, R.A., 2014. Urinary biomonitoring of phosphate flame retardants: Levels in California adults and recommendations for future studies. Environmental Science and Technology 48, 13625– 13633. 10.1021/es503445c

Dos Santos, R.S., Medina-Gali, R.M., Babiloni-Chust, I., Marroqui, L., Nadal, A., 2022. In Vitro Assays to Identify Metabolism-Disrupting Chemicals with Diabetogenic Activity in a Human Pancreatic β-Cell Model. Int. J. Mol. Sci. 23, 5040. 10.3390/ijms23095040

Escarda-Castro, E., Herráez, M.P., Lombó, M., 2021. Effects of bisphenol A exposure during cardiac cell differentiation. Environmental Pollution 286, 117567. 10.1016/j.envpol.2021.117567

Gancheva, S., Jelenik, T., Álvarez-Hernández, E., Roden, M., 2018. Interorgan Metabolic Crosstalk in Human Insulin Resistance. Physiological Reviews 98, 1371–1415. 10.1152/physrev.00015.2017

Gelbke, H.P., Kayser, M., Poole, A., 2004. OECD test strategies and methods for endocrine disruptors. Toxicology, Multi-Organic Risk Assessment of Endocrine Disrupters - Workshop 205, 17–25. 10.1016/j.tox.2004.06.034

Genitsaridi, I., Salpea, P., Salim, A., Sajjadi, S.F., Tomic, D., James, S., Thirunavukkarasu, S., Issaka, A., Chen, L., Basit, A., Luk, A.O.Y., Ma, R.C.W., Mbanya, J.-C., Ramachandran, A., Wild, S.H., Duncan, B.B., Boyko, E.J., Magliano, D.J., 2026. 11th edition of the IDF Diabetes Atlas: global, regional, and national diabetes prevalence estimates for 2024 and projections for 2050. The Lancet Diabetes & Endocrinology 14, 149–156. 10.1016/S2213-8587(25)00299-2

Go, G.-Y., Lee, S.-J., Jo, A., Lee, J.-R., Kang, J.-S., Yang, M., Bae, G.-U., 2018. Bisphenol A and estradiol impede myoblast differentiation through down-regulating Akt signaling pathway. Toxicology Letters 292, 12–19. 10.1016/j.toxlet.2018.04.019

Göckener, B., Weber, T., Rüdel, H., Bücking, M., Kolossa-Gehring, M., 2020. Human biomonitoring of per- and polyfluoroalkyl substances in German blood plasma samples from 1982 to 2019. Environment International 145, 106123. 10.1016/j.envint.2020.106123

Gu, H.J., Kim, D.-Y., Shin, S.H., Rahman, M.S., Lee, H.-S., Pang, M.-G., Kim, J.-M., Ryu, B.-Y., 2024. Genome-wide transcriptome analysis reveals that Bisphenol A activates immune responses in skeletal muscle. Environmental Research 252, 119034. 10.1016/j.envres.2024.119034

Heindel, J.J., Blumberg, B., Cave, M., Machtinger, R., Mantovani, A., Mendez, M.A., Nadal, A., Palanza, P., Panzica, G., Sargis, R., Vandenberg, L.N., vom Saal, F., 2017. Metabolism disrupting chemicals and metabolic disorders. Reproductive Toxicology 68, 3–33. 10.1016/j.reprotox.2016.10.001

Henríquez-Hernández, L.A., Ortiz-Andrelluchi, A., Álvarez-Pérez, J., Acosta-Dacal, A., Zumbado, M., Martínez-González, M.A., Boada, L.D., Salas-Salvadó, J., Luzardo, O.P., Serra-Majem, L., 2021. Human biomonitoring of persistent organic pollutants in elderly people from the Canary Islands (Spain): A temporal trend analysis from the PREDIMED and PREDIMED-Plus cohorts. Science of the Total Environment 758, 143637. 10.1016/j.scitotenv.2020.143637

Huang, S.-C., Zhou, A., Nguyen, D.T., Zhang, H.S., Benz, E.J., 2016. Protein 4.1R Influences Myogenin Protein Stability and Skeletal Muscle Differentiation*. Journal of Biological Chemistry 291, 25591–25607. 10.1074/jbc.M116.761296

Im, S., Kang, S., Kim, J.H., Oh, S.J., Pak, Y.K., 2022. Low-Dose Dioxin Reduced Glucose Uptake in C2C12 Myocytes: The Role of Mitochondrial Oxidative Stress and Insulin-Dependent Calcium Mobilization. Antioxidants 11, 2109. 10.3390/antiox11112109

Jing, J., Pu, Y., Veiga-Lopez, A., Lyu, L., 2020. In Vitro Effects of Emerging Bisphenols on Myocyte Differentiation and Insulin Responsiveness. Toxicol Sci 178, 189–200. 10.1093/toxsci/kfaa130

Kannan, K., Senthilkumar, K., Giesy, J.P., 1999. Occurrence of butyltin compounds in human blood. Environmental Science and Technology 33. 10.1021/es990011w

Kasongo, A.A., Leroux, M., Amrouche-Mekkioui, I., Belhadji-Domecq, M., Aguer, C., 2022. BPA exposure in L6 myotubes increased basal glucose metabolism in an estrogen receptor-dependent manner but induced insulin resistance. Food and Chemical Toxicology 170, 113505. 10.1016/j.fct.2022.113505

Kassotis, C.D., Hoffman, K., Völker, J., Pu, Y., Veiga-Lopez, A., Kim, S.M., Schlezinger, J.J., Bovolin, P., Cottone, E., Saraceni, A., Scandiffio, R., Atlas, E., Leingartner, K., Krager, S., Tischkau, S.A., Ermler, S., Legler, J., Chappell, V.A., Fenton, S.E., Mesmar, F., Bondesson, M., Fernández, M.F., Stapleton, H.M., 2021. Reproducibility of adipogenic responses to metabolism disrupting chemicals in the 3T3-L1 pre-adipocyte model system: An interlaboratory study. Toxicology 461, 152900. 10.1016/j.tox.2021.152900

Ke, Z.-H., Li, Y.-H., Yu, A.-L., Cai, X.-F., Lin, Y.-Y., Lin, S.-H., Zheng, C.-C., Yu, C.-X., Zheng, B.-H., Sun, Y., 2025. Human-relevant doses of bisphenol a induce insulin resistance by downregulating Irs1 expression in skeletal muscle through estrogen receptor-α. Ecotoxicology and Environmental Safety 303, 118791. 10.1016/j.ecoenv.2025.118791

La Merrill, M.A., Smith, M.T., McHale, C.M., Heindel, J.J., Atlas, E., Cave, M.C., Collier, D., Guyton, K.Z., Koliwad, S., Nadal, A., Rhodes, C.J., Sargis, R.M., Zeise, L., Blumberg, B., 2025. Consensus on the key characteristics of metabolism disruptors. Nat Rev Endocrinol 21, 245–261. 10.1038/s41574-024-01059-8

Lassar, A.B., Skapek, S.X., Novitch, B., 1994. Regulatory mechanisms that coordinate skeletal muscle differentiation and cell cycle withdrawal. Current Opinion in Cell Biology 6, 788– 794. 10.1016/0955-0674(94)90046-9

Legler, J., Zalko, D., Jourdan, F., Jacobs, M., Fromenty, B., Balaguer, P., Bourguet, W., Kos, V.M., Nadal, A., Beausoleil, C., Cristobal, S., Remy, S., Ermler, S., Margiotta-Casaluci, L., Griffin, J.L., Blumberg, B., Chesné, C., Hoffmann, S., Andersson, P.L., Kamstra, J.H., 2020. The GOLIATH project: Towards an internationally harmonised approach for testing metabolism disrupting compounds. International Journal of Molecular Sciences 21, 3480. 10.3390/ijms21103480

Liu, Y., Yao, Y., Tao, W., Liu, F., Yang, S., Zhao, A., Song, D., Li, X., 2021. Coenzyme Q10 ameliorates BPA-induced apoptosis by regulating autophagy-related lysosomal pathways. Ecotoxicology and Environmental Safety 221, 112450. 10.1016/j.ecoenv.2021.112450

Lu, X., Xie, Q., Pan, X., Zhang, R., Zhang, X., Peng, G., Zhang, Y., Shen, S., Tong, N., 2024. Type 2 diabetes mellitus in adults: pathogenesis, prevention and therapy. Sig Transduct Target Ther 9, 262. 10.1038/s41392-024-01951-9

Mangum, L.H., Howell, G.E., Chambers, J.E., 2015. Exposure to p, p′-DDE enhances differentiation of 3T3-L1 preadipocytes in a model of sub-optimal differentiation. Toxicology Letters 238, 65–71. 10.1016/j.toxlet.2015.07.009

Manning, B.D., Toker, A., 2017. AKT/PKB Signaling: Navigating the Network. Cell 169, 381–405. 10.1016/j.cell.2017.04.001

Marroqui, L., Tudurí, E., Alonso-Magdalena, P., Quesada, I., Nadal, Á., Dos Santos, R.S., 2018. Mitochondria as target of endocrine-disrupting chemicals: Implications for type 2 diabetes. J. Endocrinol. 239, R27–R45. 10.1530/JOE-18-0362

Martínez-Pinna, J., Sempere-Navarro, R., Medina-Gali, R.M., Fuentes, E., Quesada, I., Sargis, R.M., Trasande, L., Nadal, A., 2023. Endocrine disruptors in plastics alter β-cell physiology and increase the risk of diabetes mellitus. American Journal of Physiology-Endocrinology and Metabolism 324, E488–E505. 10.1152/ajpendo.00068.2023

Merz, K.E., Thurmond, D.C., 2020. Role of Skeletal Muscle in Insulin Resistance and Glucose Uptake. Compr Physiol 10, 785–809. 10.1002/cphy.c190029

Mimoto, M.S., Nadal, A., Sargis, R.M., 2017. Polluted Pathways: Mechanisms of Metabolic Disruption by Endocrine Disrupting Chemicals. Current environmental health reports 4, 208–222. 10.1007/s40572-017-0137-0

Molonia, M.S., Trischitta, S., Toscano, G., Salamone, F.L., Saija, A., Speciale, A., Cimino, F., 2026. Perfluorooctanoic acid affects *in vitro* adipogenesis in murine preadipocytes acting as an inducer of hypertrophic adipocytes. Food and Chemical Toxicology 210, 115977. 10.1016/j.fct.2026.115977

Mullainadhan, V., Viswanathan, M.P., Karundevi, B., 2017. Effect of Bisphenol-A (BPA) on insulin signal transduction and GLUT4 translocation in gastrocnemius muscle of adult male albino rat. The International Journal of Biochemistry & Cell Biology 90, 38–47. 10.1016/j.biocel.2017.07.015

Nadal, A., Fuentes, E., Muncke, J., Sargis, R.M., 2026. Microplastics, nanoplastics, and plastic chemicals: applying the key characteristics of metabolism disrupting agents shows reason for concern. Environmental Endocrinology 2, wkag001. 10.1093/enendo/wkag001

Nadal, A., Quesada, I., Tudurí, E., Nogueiras, R., Alonso-Magdalena, P., 2017. Endocrine-disrupting chemicals and the regulation of energy balance. Nature Reviews Endocrinology 13. 10.1038/nrendo.2017.51

Petersen, M.C., Shulman, G.I., 2018. Mechanisms of Insulin Action and Insulin Resistance. Physiological Reviews 98, 2133–2223. 10.1152/physrev.00063.2017

Pitchakarn, P., Karinchai, J., Buacheen, P., Imsumran, A., Wongnoppavich, A., Boonyapranai, K., Ounjaijean, S., 2025. Ficus lindsayana Leaf Extract Protects C2C12 Mouse Myoblasts Against the Suppressive Effects of Bisphenol-A on Myogenic Differentiation. International Journal of Molecular Sciences 26, 476. 10.3390/ijms26020476

Ren, X.-M., Chang, R.C., Amato, A.A., Huang, Y., Yukimtiao, B., Esser, A., Witteveen, E., Legler, J., Kamstra, J.H., Blumberg, B., 2025. Development and characterization of a standardized adipogenesis assay for testing metabolism disrupting chemicals using human bone marrow derived mesenchymal stem cells. NAM Journal 1, 100029. 10.1016/j.namjnl.2025.100029

Sarbassov, D.D., Guertin, D.A., Ali, S.M., Sabatini, D.M., 2005. Phosphorylation and Regulation of Akt/PKB by the Rictor-mTOR Complex. Science 307, 1098–1101. 10.1126/science.1106148

Szychowski, K.A., Skóra, B., Wójtowicz, A.K., 2025. Triclosan (TCS) promotes lipid accumulation in the mouse adipocyte (3T3-L1) cell line *via* peroxisome proliferator activated receptor gamma (PPARγ) pathway. Toxicology and Applied Pharmacology 503, 117482. 10.1016/j.taap.2025.117482

Tachachartvanich, P., Rusit, X., Tong, J., Mann, C., La Merrill, M.A., 2024. Perinatal triphenyl phosphate exposure induces metabolic dysfunctions through the EGFR/ERK/AKT signaling pathway: Mechanistic *in vitro* and *in vivo* studies. Ecotoxicology and Environmental Safety 269, 115756. 10.1016/j.ecoenv.2023.115756

Tang, J.X., Thompson, K., Taylor, R.W., Oláhová, M., 2020. Mitochondrial OXPHOS Biogenesis: Co-Regulation of Protein Synthesis, Import, and Assembly Pathways. International Journal of Molecular Sciences 21, 3820. 10.3390/ijms21113820

Tipbunjong, C., Thitiphatphuvanon, T., Pholpramool, C., Surinlert, P., 2024. Bisphenol-A Abrogates Proliferation and Differentiation of C2C12 Mouse Myoblasts via Downregulation of Phospho-P65 NF-κB Signaling Pathway. Journal of Toxicology 2024, 3840950. 10.1155/2024/3840950

Tschersich, C., Murawski, A., Schwedler, G., Rucic, E., Moos, R.K., Kasper-Sonnenberg, M., Koch, H.M., Brüning, T., Kolossa-Gehring, M., 2021. Bisphenol A and six other environmental phenols in urine of children and adolescents in Germany – human biomonitoring results of the German Environmental Survey 2014–2017 (GerES V). Science of the Total Environment 763. 10.1016/j.scitotenv.2020.144615

Vandenberg, L.N., Chahoud, I., Heindel, J.J., Padmanabhan, V., Paumgartten, F.J.R., Schoenfelder, G., 2010. Urinary, circulating, and tissue biomonitoring studies indicate widespread exposure to bisphenol A. Environmental Health Perspectives 118, 1055–1070. 10.1289/ehp.0901716

Vercellino, I., Sazanov, L.A., 2022. The assembly, regulation and function of the mitochondrial respiratory chain. Nat Rev Mol Cell Biol 23, 141–161. 10.1038/s41580-021-00415-0

Wagatsuma, A., Sakuma, K., 2013. Mitochondria as a Potential Regulator of Myogenesis. The Scientific World Journal 2013, 593267. 10.1155/2013/593267

Walsh, K., Perlman, H., 1997. Cell cycle exit upon myogenic differentiation. Current Opinion in Genetics & Development 7, 597–602. 10.1016/S0959-437X(97)80005-6

Wong, C.Y., Al-Salami, H., Dass, C.R., 2020. C2C12 cell model: its role in understanding of insulin resistance at the molecular level and pharmaceutical development at the preclinical stage. Journal of Pharmacy and Pharmacology 72, 1667–1693. 10.1111/jphp.13359

Xie, H.Q., Xia, Y., Xu, T., Chen, Y., Fu, H., Li, Y., Luo, Y., Xu, L., Tsim, K.W.K., Zhao, B., 2018. 2,3,7,8-Tetrachlorodibenzo-p-dioxin induces alterations in myogenic differentiation of C2C12 cells. Environmental Pollution 235, 965–973. 10.1016/j.envpol.2017.12.016

Yang, G., Xu, T., Hao, D., Zhu, R., An, J., Chen, Y., Xu, L., Zhao, B., Xie, H.Q., 2025. Dioxin-like effects of an emerging contaminant 1,3,6,8-tetrabromocarbazole on the myogenic differentiation of mouse C2C12 cells. Environmental Research 268, 120758. 10.1016/j.envres.2025.120758

