## Supplementary Material for "Metabolism-disrupting chemicals alter myogenic differentiation and insulin signaling in C2C12 cells"

| Antibody | Manufacturer | Catalogue number | Species raised in | Dilution | RRID |
| --- | --- | --- | --- | --- | --- |
| p-IRS1$^{612}$ | Thermo Fisher Scientific | 44-816G | Rabbit, polyclonal | 1:1000 | AB_2533768 |
| p-AKT$^{473}$ | Cell Signaling Technology | 4060 | Rabbit, polyclonal | 1:10000 | AB_2315049 |
| p-AKT$^{308}$ | Cell Signaling Technology | 9275 | Rabbit, polyclonal | 1:1000 | AB_329828 |
| IRS1 | Millipore | 06-248 | Rabbit, polyclonal | 1:1000 | AB_2127890 |
| AKT | Cell Signaling Technology | 9272 | Rabbit, polyclonal | 1:5000 | AB_329827 |
| MyHC | Millipore | 05-716 | Mouse, monoclonal | 1:1000 | AB_309930 |
| α-Tubulin | Sigma | T9026 | Mouse, monoclonal | 1:5000 | AB_477593 |
| β-actin | Cell Signaling Technology | 8457 | Rabbit, monoclonal | 1:1000 | AB_10950489 |
| Goat anti-mouse IgG | Bio-rad | 170-6516 | Goat, polyclonal | 1:5000 | AB_11125547 |
| Goat anti-rabbit IgG | Bio-rad | 170-6515 | Goat, polyclonal | 1:5000 | AB_11125142 |

**Supplementary Table 1. Antibodies used in the present study.**

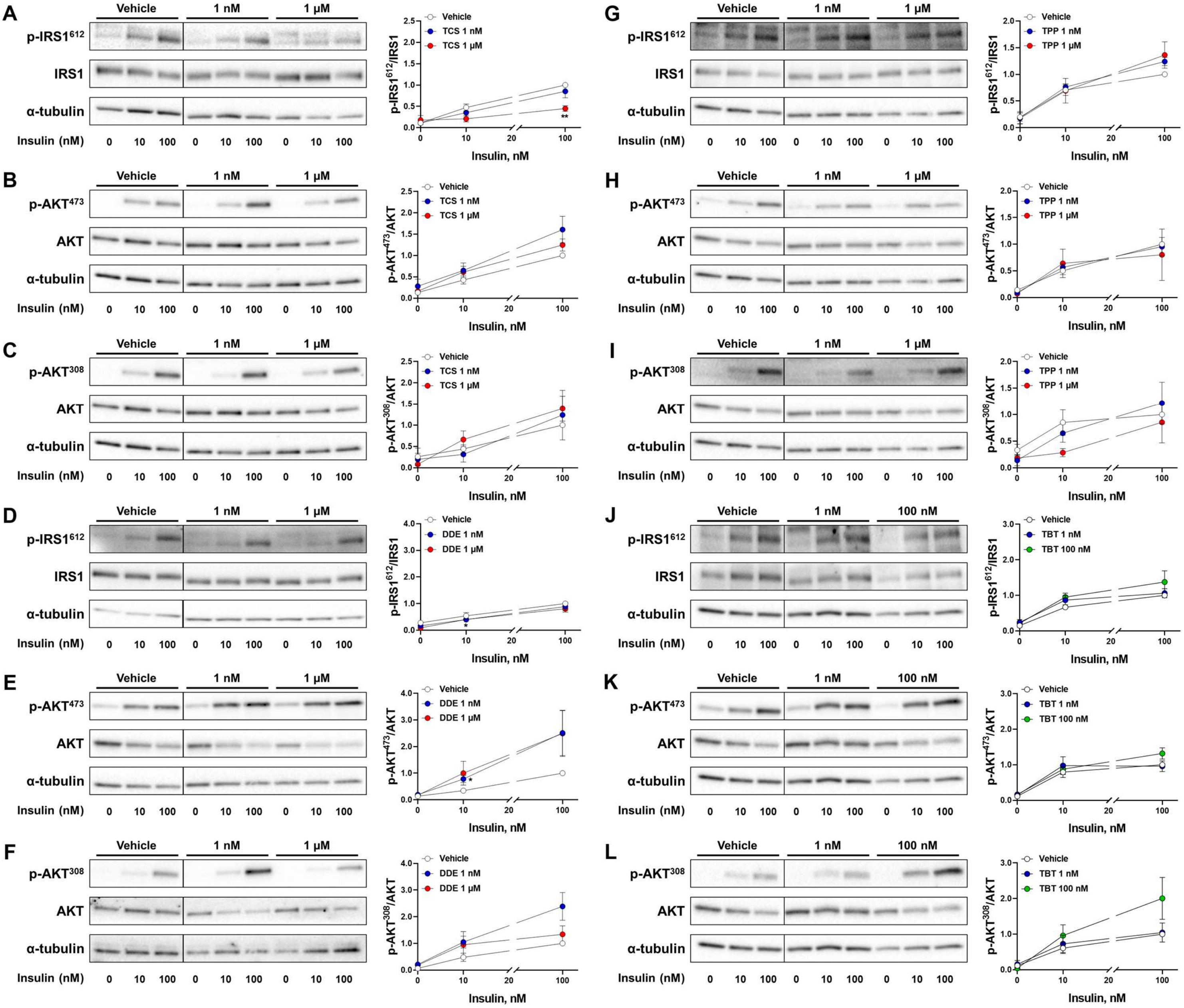


**Supplementary Figure 1. Insulin signaling pathway upon MDC exposure.** After differentiation, C2C12 myotubes were treated with vehicle (DMSO) or different doses of TCS (A-C), DDE (D-F), TPP (G-I), or TBT (J-L) for 48 h. Protein expression was measured by Western blot. Representative images and densitometry results are presented for p-$IRS1^{612}$ (A,D,G,J), p-$AKT^{473}$ (B,E,H,K), and p-$AKT^{308}$ (C,F,I,L). Values were normalized to total protein (IRS1 or AKT), and then to vehicle-treated cells stimulated with 100 nM insulin (considered as 1). Data are shown as means ± SEM of 4-9 independent experiments. * $p \leq 0.05$, ** $p \leq 0.01$ vs. Vehicle. Two-way ANOVA.

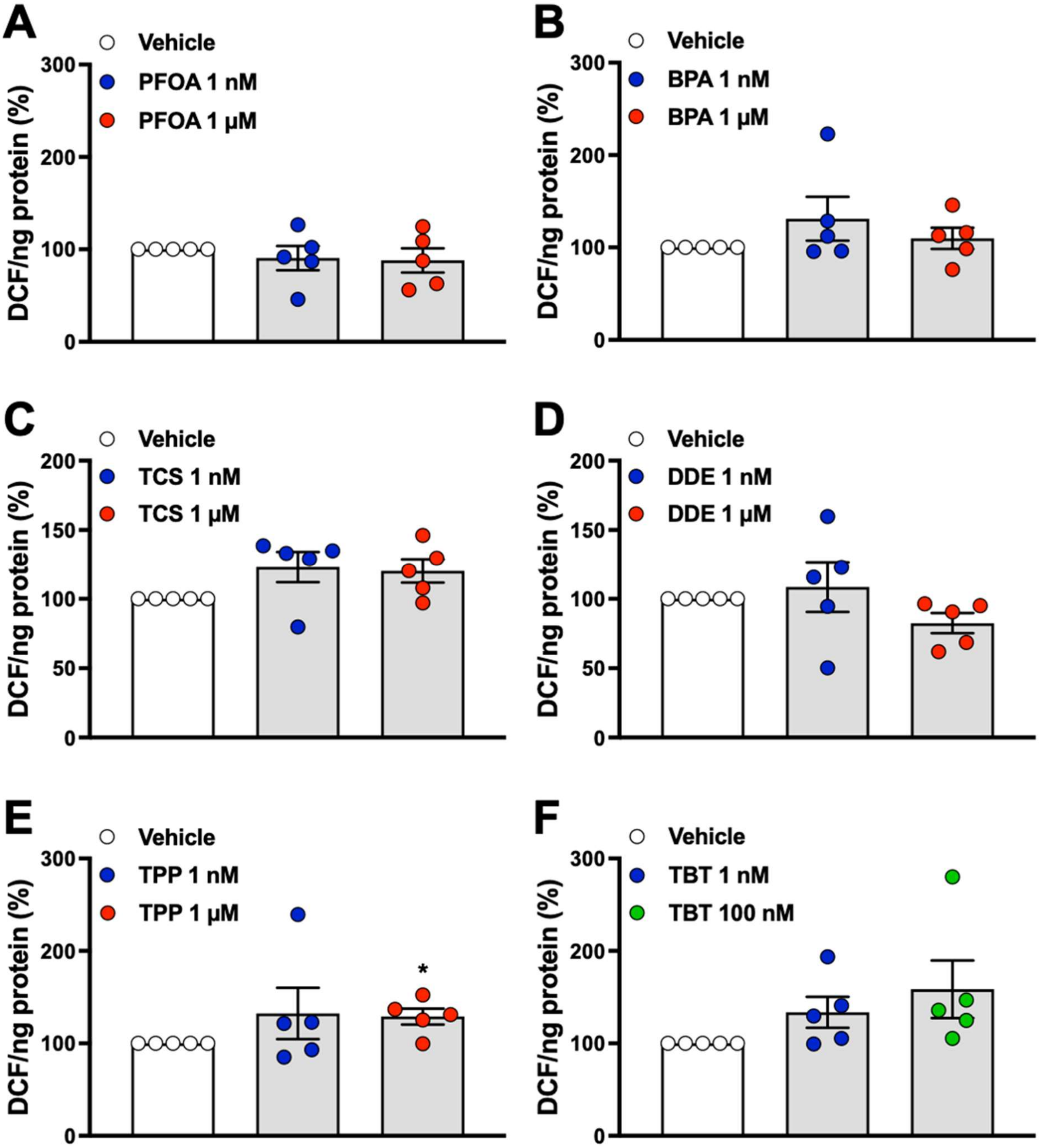


**Supplementary Figure 2. ROS production upon MDC exposure.** After differentiation, C2C12 myotubes were treated with vehicle (DMSO) or different doses of PFOA (A), BPA (B), TCS (C), DDE (D), TPP (E), or TBT (F) for 48 h. ROS production was measured by oxidation of the fluorescent probe 2′,7′-dichlorofluorescein diacetate (DCF) and normalized by total protein. Results are expressed as % vehicle-treated cells. Data are shown as means ± SEM of 5 independent experiments (each dot represents an independent experiment). *$p \leq 0.05$ vs. Vehicle. One-way ANOVA.

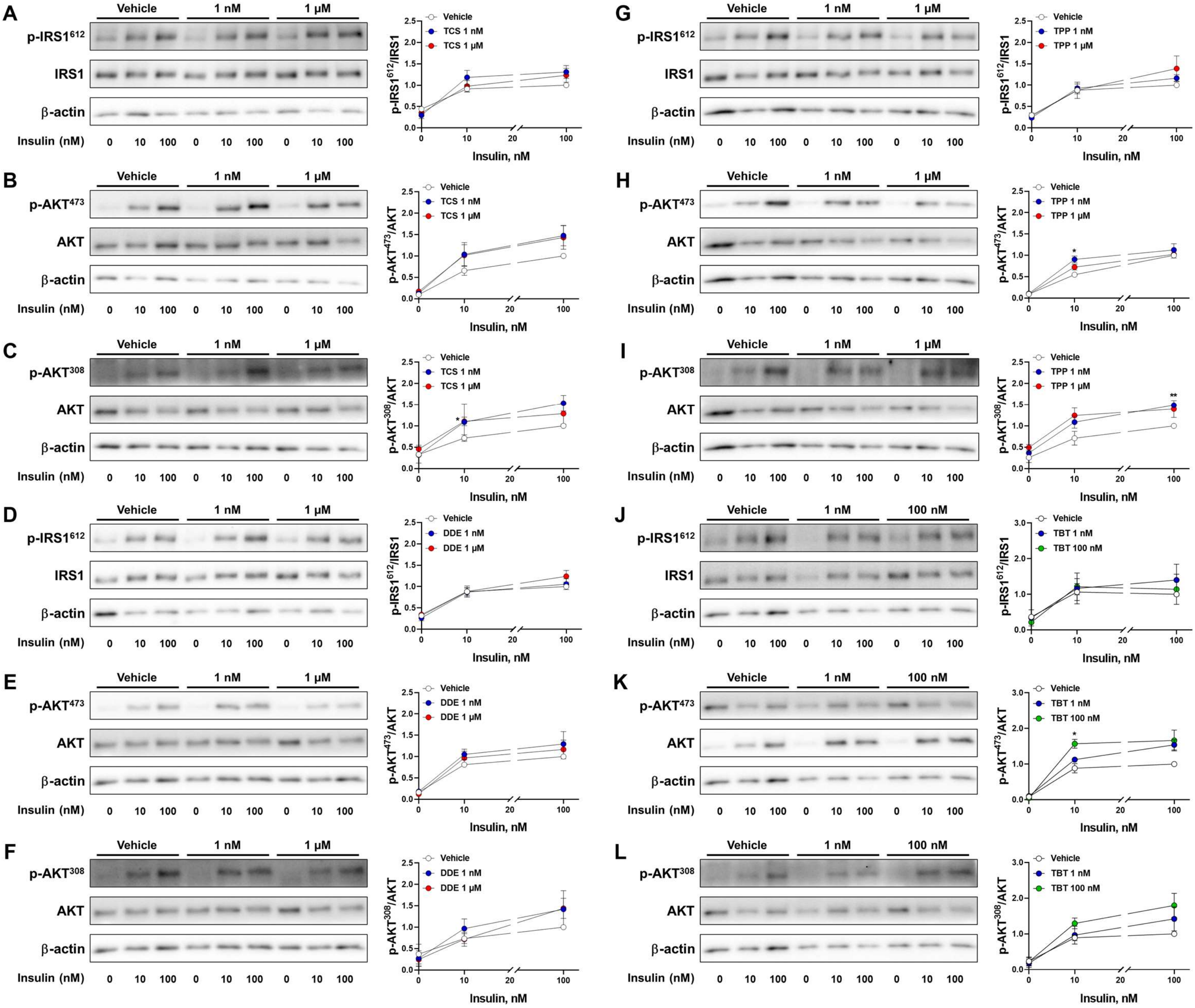


**Supplementary Figure 3. Insulin signaling pathway upon MDC exposure.** After differentiation, C2C12 myotubes were treated with vehicle (DMSO) or different doses of TCS (A-C), DDE (D-F), TPP (G-I), or TBT (J-L) throughout the differentiation process. Protein expression was measured by Western blot. Representative images and densitometry results are presented for p-IRS1$^{612}$ (A,D,G,J), p-AKT$^{473}$ (B,E,H,K), and p-AKT$^{308}$ (C,F,I,L). Values were normalized to total protein (IRS1 or AKT), and then to vehicle-treated cells stimulated with 100 nM insulin (considered as 1). Data are shown as means ± SEM of 4 independent experiments. *$p \leq 0.05$ and ** $p \leq 0.01$ vs. Vehicle. Two-way ANOVA.

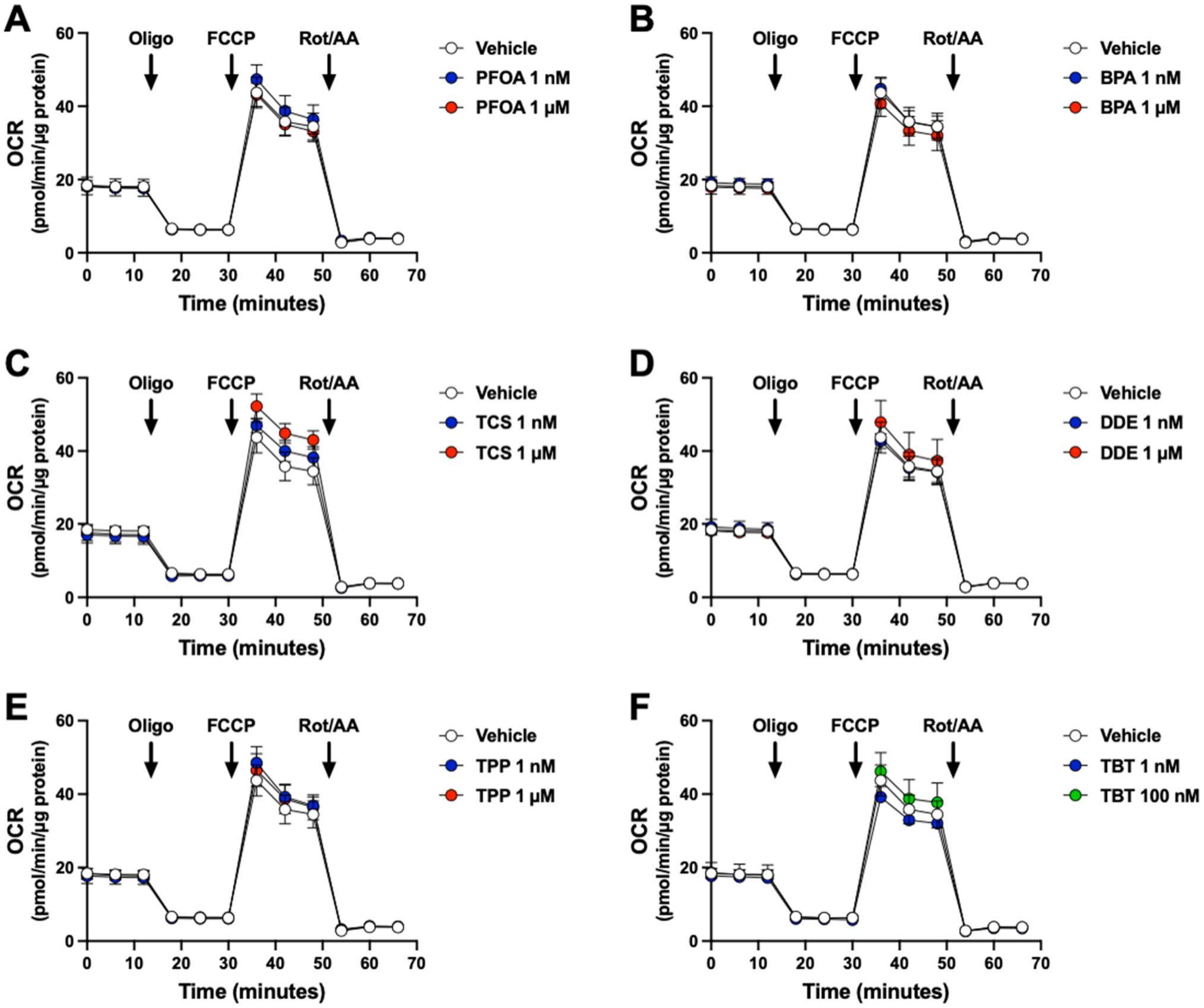


**Supplementary Figure 4. Mitochondrial oxygen consumption upon MDC exposure**. C2C12 cells were treated with vehicle (DMSO) or different doses of PFOA (A), BPA (B), TCS (C), DDE (D), TPP (E), or TBT (F) throughout the differentiation process. Oxygen Consumption Rates (OCR) were obtained at baseline and after addition of 1 µM oligomycin (Oligo), 2 µM FCCP, and 0.75 µM rotenone + 0.75 µM antimycin A (Rot/AA). OCR values were normalized to protein content. Data are shown as means ± SEM of 4 independent experiments.

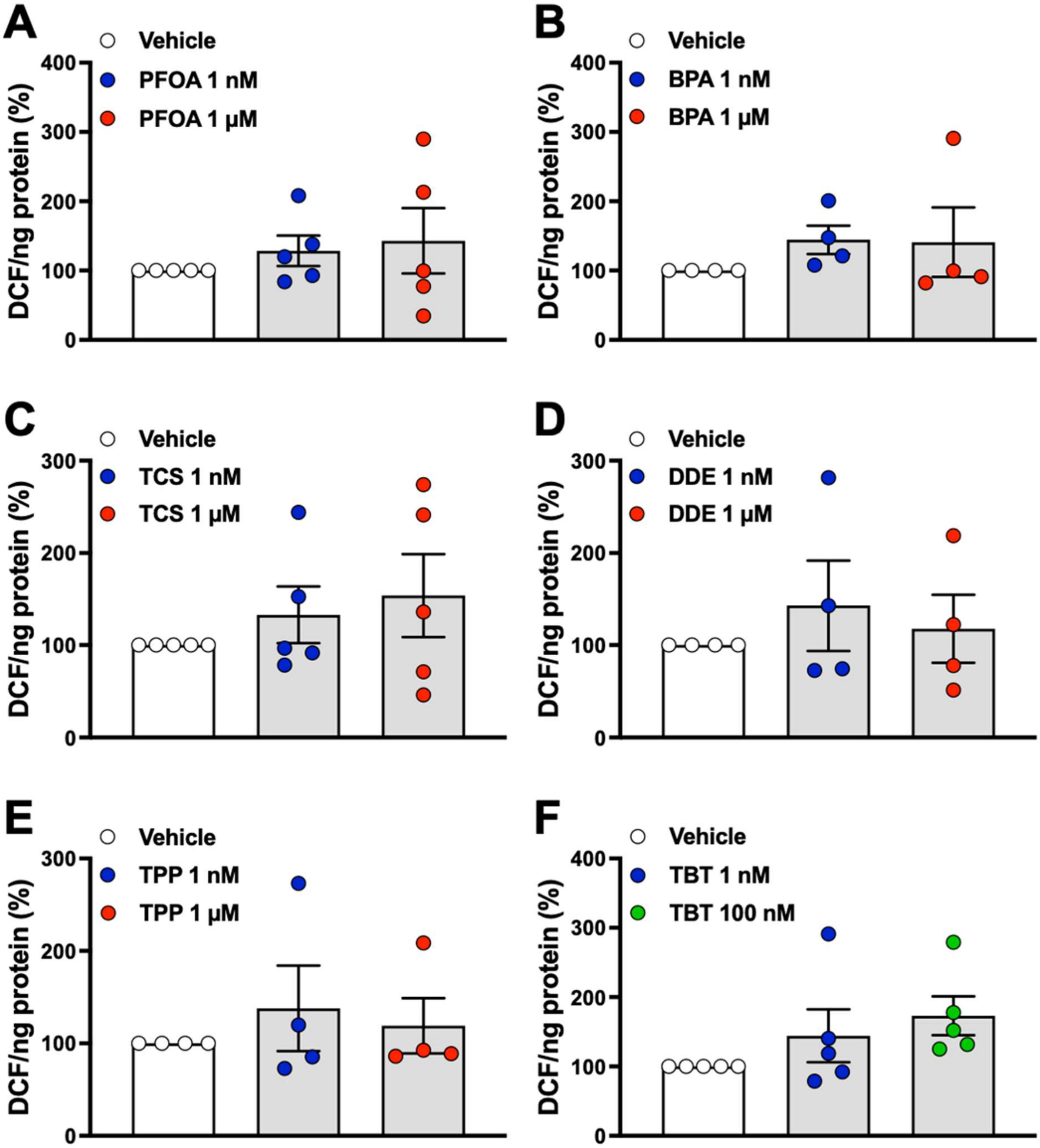



**Supplementary Figure 5. ROS production upon MDC exposure.** C2C12 myotubes were treated with vehicle (DMSO) or different doses of PFOA (A), BPA (B), TCS (C), DDE (D), TPP (E), or TBT (F) throughout the differentiation process. ROS production was measured by oxidation of the fluorescent probe 2′,7′-dichlorofluorescein diacetate (DCF) and normalized by total protein. Results are expressed as % vehicle-treated cells. Data are shown as means ± SEM of 5 independent experiments (each dot represents an independent experiment).

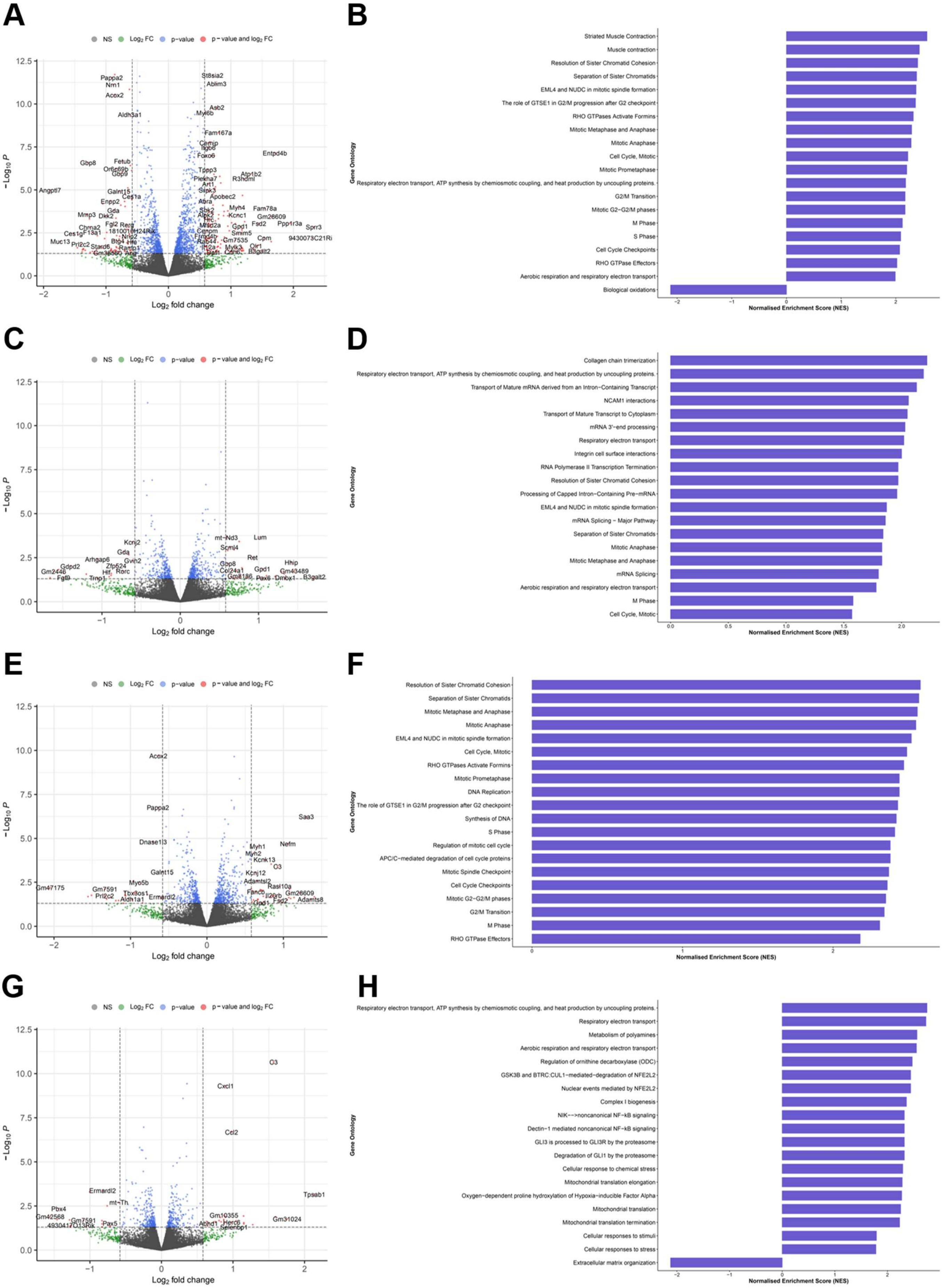

A
NS
$Log_2$ FC
p−value
p − value and $log_2$ FC
$-Log_{10} P$
12.5
10.0
7.5
5.0
2.5
0.0
Pappa2
Nrn1
Acox2
Aldh3a1
Gbp8
Fetub
Or6c69b
Gbp9
Angptl7
Galnt15
Ces1a
Enpp2
Gda
Mmp3
Dkk2
Fgl2
Rerg
Chrna2
1810010H24Rik
Ces1g
F13a1
Nrip2
Muc13
Btg4
Hfe
Prl2c2
Stard6
Ramp1
Gm38560
Ang
St8sia2
Ablim3
Asb2
Myl6b
Fam167a
Cemip
Itgb6
Foxo6
Entpd4b
Tppp3
Atp1b2
Plekha7
R3hdml
Art1
Srpk3
Apobec2
Abra
Myh4
Fam78a
Sbk2
Alpk2
Kcnc1
Gm28609
Hrc
Mfsd2a
Gpd1
Fsd2
Ppp1r3a
Sprr3
Cenpm
Smim5
Frmd4b
Cpm
9430073C21Ri
Rab44
Gm7535
Il12a
Mylk3
Olr1
Dpf1
Cdh6
B3galt2
−2
−1
0
1
2
$Log_2$ fold change
B
Gene Ontology
Striated Muscle Contraction
Muscle contraction
Resolution of Sister Chromatid Cohesion
Separation of Sister Chromatids
EML4 and NUDC in mitotic spindle formation
The role of GTSE1 in G2/M progression after G2 checkpoint
RHO GTPases Activate Formins
Mitotic Metaphase and Anaphase
Mitotic Anaphase
Cell Cycle, Mitotic
Mitotic Prometaphase
Respiratory electron transport, ATP synthesis by chemiosmotic coupling, and heat production by uncoupling proteins.
G2/M Transition
Mitotic G2−G2/M phases
M Phase
S Phase
Cell Cycle Checkpoints
RHO GTPase Effectors
Aerobic respiration and respiratory electron transport
Biological oxidations
−2
−1
0
1
2
Normalised Enrichment Score (NES)
C
NS
$Log_2$ FC
p−value
p − value and $log_2$ FC
$-Log_{10} P$
12.5
10.0
7.5
5.0
2.5
0.0
Kcnj2
Gda
Arhgap6
Gvin2
Gdpd2
Zfp524
Gm2446
Hlf
Rorc
Fgf9
Trnp1
mt−Nd3
Lum
Scml4
Ret
Gbp8
Hhip
Col24a1
Gpd1
Gm43489
Gm8186
Pax6
Dmbx1
B3galt2
−1
0
1
$Log_2$ fold change
D
Gene Ontology
Collagen chain trimerization
Respiratory electron transport, ATP synthesis by chemiosmotic coupling, and heat production by uncoupling proteins.
Transport of Mature mRNA derived from an Intron−Containing Transcript
NCAM1 interactions
Transport of Mature Transcript to Cytoplasm
mRNA 3'−end processing
Respiratory electron transport
Integrin cell surface interactions
RNA Polymerase II Transcription Termination
Resolution of Sister Chromatid Cohesion
Processing of Capped Intron−Containing Pre−mRNA
EML4 and NUDC in mitotic spindle formation
mRNA Splicing − Major Pathway
Separation of Sister Chromatids
Mitotic Anaphase
Mitotic Metaphase and Anaphase
mRNA Splicing
Aerobic respiration and respiratory electron transport
M Phase
Cell Cycle, Mitotic
0.0
0.5
1.0
1.5
2.0
Normalised Enrichment Score (NES)
E
NS
$Log_2$ FC
p−value
p − value and $log_2$ FC
$-Log_{10} P$
12.5
10.0
7.5
5.0
2.5
0.0
Acox2
Pappa2
Dnase1l3
Galnt15
Myo5b
Gm47175
Gm7591
Tbx3os1
Prl2c2
Aldh1a1
Ermardl2
Saa3
Nefm
Myh1
Myh2
Kcnk13
O3
Kcnj12
Adamtsl2
Rasl10a
Fancb
Il20rb
Gm28609
Fsd2
Adamts8
Gpd1
−2
−1
0
1
$Log_2$ fold change
F
Gene Ontology
Resolution of Sister Chromatid Cohesion
Separation of Sister Chromatids
Mitotic Metaphase and Anaphase
Mitotic Anaphase
EML4 and NUDC in mitotic spindle formation
Cell Cycle, Mitotic
RHO GTPases Activate Formins
Mitotic Prometaphase
DNA Replication
The role of GTSE1 in G2/M progression after G2 checkpoint
Synthesis of DNA
S Phase
Regulation of mitotic cell cycle
APC/C−mediated degradation of cell cycle proteins
Mitotic Spindle Checkpoint
Cell Cycle Checkpoints
Mitotic G2−G2/M phases
G2/M Transition
M Phase
RHO GTPase Effectors
0
1
2
Normalised Enrichment Score (NES)
G
NS
$Log_2$ FC
p−value
p − value and $log_2$ FC
$-Log_{10} P$
12.5
10.0
7.5
5.0
2.5
0.0
O3
Cxcl1
Ccl2
Ermardl2
mt−Th
Tpsab1
Pbx4
Gm42568
Gm7591
Pax5
4930417O13Rik
Gm10355
Gm31024
Abhd1
Herc6
Selenbp1
−1
0
1
2
$Log_2$ fold change
H
Gene Ontology
Respiratory electron transport, ATP synthesis by chemiosmotic coupling, and heat production by uncoupling proteins.
Respiratory electron transport
Metabolism of polyamines
Aerobic respiration and respiratory electron transport
Regulation of ornithine decarboxylase (ODC)
GSK3B and BTRC:CUL1−mediated−degradation of NFE2L2
Nuclear events mediated by NFE2L2
Complex I biogenesis
NIK−−>noncanonical NF−kB signaling
Dectin−1 mediated noncanonical NF−kB signaling
GLI3 is processed to GLI3R by the proteasome
Degradation of GLI1 by the proteasome
Cellular response to chemical stress
Mitochondrial translation elongation
Oxygen−dependent proline hydroxylation of Hypoxia−inducible Factor Alpha
Mitochondrial translation
Mitochondrial translation termination
Cellular responses to stimuli
Cellular responses to stress
Extracellular matrix organization
−2
−1
0
1
2
Normalised Enrichment Score (NES)

**Supplementary Figure 6. Transcriptomic landscape of C2C12 myotubes upon MDC exposure**. C2C12 cells were treated with vehicle (DMSO) or 1 nM of TCS, DDE, TPP, or TBT throughout the differentiation process. Total RNA was extracted and mRNA-seq analysis performed. (A,C,E,G) Volcano plot displays the distribution of significant DEGs in cells treated with TCS (A), DDE (C), TPP (E), or TBT (G). Downregulated and upregulated DEGs are represented with red dots. (B,D,F,I) A GSEA analysis of all expressed genes with the Reactome database show enriched and depleted gene sets in cells treated with TCS (B), DDE (D), TPP (F), or TBT (I). Selected pathways are shown as bar plots with normalized enrichment scores on the x axis.
